# Suppression of Fatty Acid Oxidation Rewires Pentose Phosphate Pathway Flux to Enable Cardiomyocyte Cell Cycle Reentry

**DOI:** 10.64898/2026.11.28.768704

**Authors:** Sarah M Houser, Matthew Wang, Timothy R Koves, Guo-Fang Zhang, Jessie Axsom, Kirill Batmanov, Tomoya Sakamoto, Teresa C. Leone, Jae Woo Jung, Li Li, Zoltan Arany, Deborah M Muoio, Daniel P Kelly

**Author notes:** Corresponding Author: Daniel P. Kelly, M.D., Perelman School of Medicine, University of Pennsylvania 3400 Civic Center Blvd., Smilow Translational Research Center, Room 11-122 Philadelphia, PA 19104.

## Abstract

Cardiomyocytes undergo metabolic, contractile, and cell cycle reprogramming during postnatal cardiac maturation. These changes include a fuel metabolic shift from glucose to fatty acid oxidation and permanent cell cycle exit. We sought to test the hypothesis that changes in fuel utilization serve a primary role in the cardiomyocyte maturation that occurs in heart during fetal to adult transition. To this end, we targeted the nuclear receptor peroxisome proliferator-activated receptor alpha (PPARα), a master regulator of fatty acid utilization, in adult mouse cardiomyocytes and in cultured neonatal rat ventricular cardiomyocytes and examined cellular differentiation, including cell cycle activity. Postnatal loss of PPARα in cardiomyocytes resulted in mitochondria with decreased capacity for fatty acid fuels, enhanced glucose metabolism, and signatures of cell cycle reentry. Following ischemic injury, icsPPARαKO hearts exhibited increased cardiomyocyte cell cycle activity, particularly in ischemic zones, and reduced ventricular dysfunction and remodeling. Mechanistically, we found that enhanced glucose uptake and pentose phosphate pathway (PPP) flux was necessary for cardiomyocyte cell cycle activity in PPARα-deficient cardiomyocytes. Moreover, altering PPP carbon flux was sufficient to induce cardiomyocyte cell cycle reentry. Finally, TAZ stabilization was identified as a potential cell cycle signaling mechanism in icsPPARαKO hearts. These results demonstrate that fetal reprogramming of cardiomyocyte fuel metabolism reactivates cell cycle activity and identify a new candidate mechanism to reduce ischemic heart disease.

## INTRODUCTION

Following birth, cardiomyocytes undergo structural, functional and metabolic maturation to support the increasing energetic and mechanical demands of the adult heart. During this early postnatal period, cardiomyocytes exit the cell cycle and lose the capacity to proliferate.^1^ As a result, following cardiac injury and cell death, cardiomyocytes are unable to be regenerated. This permanent loss of functional cardiac muscle contributes to the progression of heart failure following myocardial infarction and other causes of heart failure.^2^ Understanding the mechanisms that determine cell cycle activity in the developing cardiomyocyte is necessary to unlock proliferative capacity in the diseased and aging adult heart.

Cardiomyocyte metabolism during development is closely associated with the state of cellular maturation. The immature, proliferative cardiomyocyte largely utilizes glucose and lactate as fuel sources. It is thought that glycolysis feeds anabolic growth pathways necessary to support proliferation and growth such as the pentose phosphate pathway (PPP), amino acid synthesis and the hexosamine biosynthesis pathway (HBP).^3^ Activation of these pathways is a key characteristic of the oncogenic transformation that occurs in tumor cells,^4^ suggesting a critical role in cellular proliferation. The adult heart, while metabolically flexible, primarily utilizes fatty acids via oxidation in mitochondria as a bioenergetically rich fuel to generate sufficient ATP levels necessary to support continuous contractile function.^5^ Notably, this fetal to adult shift towards oxidative fuel metabolism occurs coincident with the cessation of cardiomyocyte proliferation following birth. The role of this postnatal shift as a primary driver versus secondary enabler of cardiomyocyte cell cycle arrest is unknown.^6^ While altering fatty acid^7^ or glucose utilization^8,9^ have been shown to induce adult cardiomyocyte cell cycle activity and proliferation, additional evidence is necessary to delineate the specific fuel metabolic pathways involved in driving cell cycle reentry.

In this study we sought to determine whether fetal metabolic reprogramming is sufficient to drive adult cardiomyocyte cell cycle activity and, if so, to identify the specific pathway involved in the cellular reprogramming. To this end, we focused on the transcriptional circuitry that controls cardiac perinatal fuel shifts. The nuclear receptor peroxisome proliferator-activated receptor (PPAR) is a master regulator of fatty acid utilization in many cell types^10^ and is required for the full fetal to adult enhancement of fatty acid oxidation in cardiomyocytes.^11,12^ Notably, the expression of PPARα in cardiomyocytes is robustly upregulated following birth starting at postnatal day 3 resulting in an approximately 30-fold increase from embryonic day 14.5. In comparison, the related nuclear receptor PPARδ, which also regulates genes involved in cardiomyocyte fatty acid utilization^13^ is only modestly increased.^14^ In addition, PPARα expression pattern coincides with the cardiomyocyte switch from proliferative to hypertrophic growth as demonstrated in rodents.^15^ Thus, we chose to target PPARα in postnatal cardiomyocytes in mice as a model to partially cripple the capacity for fatty acid utilization and re-activate a fetal fuel utilization pattern. Our results demonstrate that fetal metabolic reprogramming is sufficient to drive cardiomyocyte cell cycle reentry through a glucose/PPP-dependent mechanism. In addition, cardiomyocyte PPARα deficiency exerts protective effects against pathologic cardiac remodeling following ischemia-reperfusion insult.

## RESULTS

### Postnatal loss of PPARα reduces cardiac mitochondrial fatty acid oxidation

To reprogram fatty acid utilization in vivo in the adult heart, we developed a tamoxifen-inducible, cardiomyocyte-specific PPARα “knock-out” mouse line αMHC-MerCreMer-PPARα^f/f^ (icsPPARαKO). Downregulation of *Ppara* transcript and canonical gene targets were confirmed in isolated adult cardiomyocytes 1 week after tamoxifen injection compared to tamoxifen-administered PPARα^f/f^ controls (Figure 1A). Bulk RNA sequencing (RNAseq) analysis conducted on adult icsPPARαKO heart samples 2 weeks post-tamoxifen injection confirmed downregulation of a broad array of PPARα target genes involved in fatty acid utilization and branched-chain amino acid catabolism (Figure 1B). Pathway analysis identified the mitochondrion as the highest enriched cellular component for downregulated genes in icsPPARαKO hearts (Figure S1A), coinciding with the localization of fatty acid oxidation pathways. While upregulated gene expression changes were not as robust, several biological processes associated with cellular structure including cell-cell adhesion by integrins, morphology, and biological quality control were enhanced in icsPPARαKO hearts (Figure 1B).

**Figure 1:**
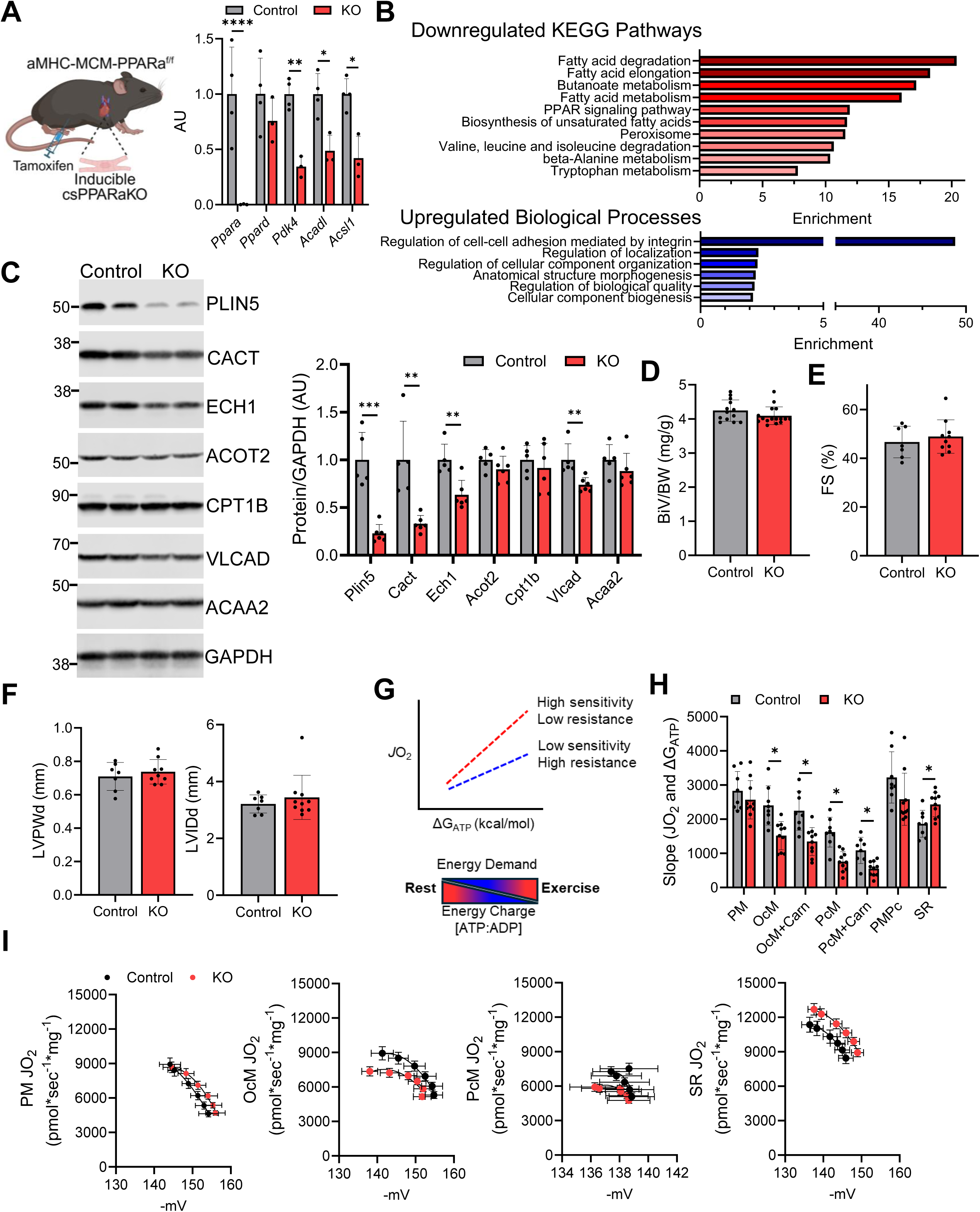
Postnatal icsPPARαKO hearts demonstrate reduced mitochondrial fatty acid utilization. (A) Schematic of tamoxifen (TAM)-inducible, cardiomyocyte-specific PPARαKO mouse model (icsPPARαKO) and validation of gene target downregulation in isolated cardiomyocytes from control (n=4) and icsPPARαKO (n=3) hearts one week post TAM. (B) KEGG pathway analysis of downregulated genes and GO biological processes of upregulated genes in control (n=9) and icsPPARαKO (n=11) hearts. (C) Representative immunoblot (left) and quantification of mitochondrial protein changes (right) in control (n=5) and icsPPARαKO (n=6) hearts. (D) Biventricular weight normalized to body weight in control (n=13) and icsPPARαKO (n=16) mice. Echocardiographic measurements of (E) fractional shortening and (F) diastolic left-ventricular posterior wall thickness and internal diameter in control (n=7) and icsPPARαKO (n=10) mice. (G) Schematic of isolated mitochondrial respiration as a function of energetic demand by creatine kinase clamp. (H) Respiratory conductance and (I) respiratory efficiency (respiration as a function of membrane potential) of mitochondria isolated from control (n=8) and icsPPARαKO (n=10) hearts supplied with the denoted substrates. A leftward shifts indicates decreased efficiency. PM: pyruvate/malate, OcM: octanoyl-L-carnitine/malate, PcM: palmitoyl-L-carnitine/malate, SR: succinate/rotenone, Carn: carnitine. * p<0.05, ** p<0.01, *** p<0.001, and *** P<0.0001 by two-tailed t-test.

To assess the expression of PPARα gene targets at the protein level in icsPPARαKO heart, several of the top downregulated mitochondrial genes (Figure S1A) were analyzed by immunoblotting at two weeks (Figure 1C) and eight weeks (Figure S1B) post-tamoxifen, given that mitochondrial protein turnover rates are generally lower in the adult heart compared to other organs.^16^ PLIN5, CACT (*Slc25a20*), ECH1 and VLCAD were significantly downregulated at both two and eight weeks post-tamoxifen. These results indicate that proteins involved in multiple steps of cardiomyocyte fatty acid utilization were altered at both the two and eight week timepoints, including lipolysis, partitioning of fatty acids to the mitochondria (PLIN5),^17^ inner membrane fatty acid transport (CACT),^18^ and beta-oxidation (ECH1, VLCAD).^19,20^ Despite these changes in fatty acid utilization genes, cardiac ventricular weight (Figure 1D), function (Figure 1E), and chamber size (Figure 1F) were normal. Together, these results demonstrate a generalized downregulation of PPARα targets involved in fatty acid utilization as early as two weeks post-tamoxifen in icsPPARαKO hearts.

We next assessed mitochondrial fuel utilization in icsPPARαKO mice. Mitochondria isolated from control and icsPPARαKO hearts two weeks after tamoxifen administration were subjected to a creatine kinase clamp protocol allowing assessment of respiration under increasing energetic demands in the presence of select fuel substrates.^21^ The resulting slope reflects the mitochondrial respiratory conductance (Figure 1G, S2A). As expected, the normal control cardiac mitochondria exhibited substrate flexibility, oxidizing various fuel sources to generate a similar respiratory conductance (Figure 1H).^22^ In contrast, mitochondria from icsPPARαKO hearts exhibited a marked decrease in respiratory conductance when driven by medium- (octanoylcarnitine) or long- (palmitoylcarnitine) chain fatty acids. Mitochondria from icsPPARαKO hearts did not demonstrate a clear difference in overall membrane potential for any tested substrate (Figure S2B). However, respiratory efficiency of fatty acid-fueled icsPPARαKO cardiac mitochondria was impaired, as indicated by a leftward shift in the relationship between the membrane potential and oxygen consumption (Figure 1I). Taken together, these results are consistent with gene expression data and protein analysis demonstrating a global downregulation of mitochondrial fatty acid utilization.

Reduced fatty acid oxidation can result in a metabolic bottleneck and free carnitine supplementation has been shown to relieve the CoA sequestration that can be detrimental to mitochondrial flexibility.^23^ Addition of carnitine alongside fatty acid fuels did not rescue respiratory dysfunction, suggesting that PPARαKO reduced respiratory capacity is not due to acyl-CoA bottlenecking (Figure 1H). Similarly, the addition of pyruvate to palmitoylcarnitine rescued respiratory capacity, indicating that pyruvate respiratory conductance was unaffected by PPARαKO and that the reduced oxidative capacity is specific for fatty acid fuels. Furthermore, fuel utilization alterations were independent of electron transport chain dysfunction as conductance directly from succinate via Complex II was not diminished. Expression of electron transport chain protein levels were largely unchanged with only a mild but significant reduction in the electron transport chain protein MT-CO1 of Complex IV (Figure S1C). Together, these findings further indicate that overall mitochondrial function is largely intact despite decreased capacity for fatty acid fuels.

### PPARαKO cardiomyocytes exhibit signatures of sarcomere disassembly and cell cycle reentry

Given the upregulation of genes associated with cellular morphology (Figure 1B), we were interested in whether postnatal loss of PPARα induces structural immaturity. Cardiomyocytes isolated from adult icsPPARαKO hearts exhibited a decreased width-to-length aspect ratio compared to controls, primarily driven by reduced width (Figure 2A), a morphological change known to be associated with cardiomyocyte cell cycle reentry and proliferation.^24^ Sarcomere structure was also assessed by immunofluorescence (Figure 2B). In PPARαKO cardiomyocytes, filamentous actin (F-actin) appeared disrupted while z-line (sarcomeric actinin) integrity was maintained. Specifically, F-actin dispersion was increased and fluorescent intensity was decreased (Figure 2C), suggesting early stages of sarcomere disorganization.

**Figure 2:**
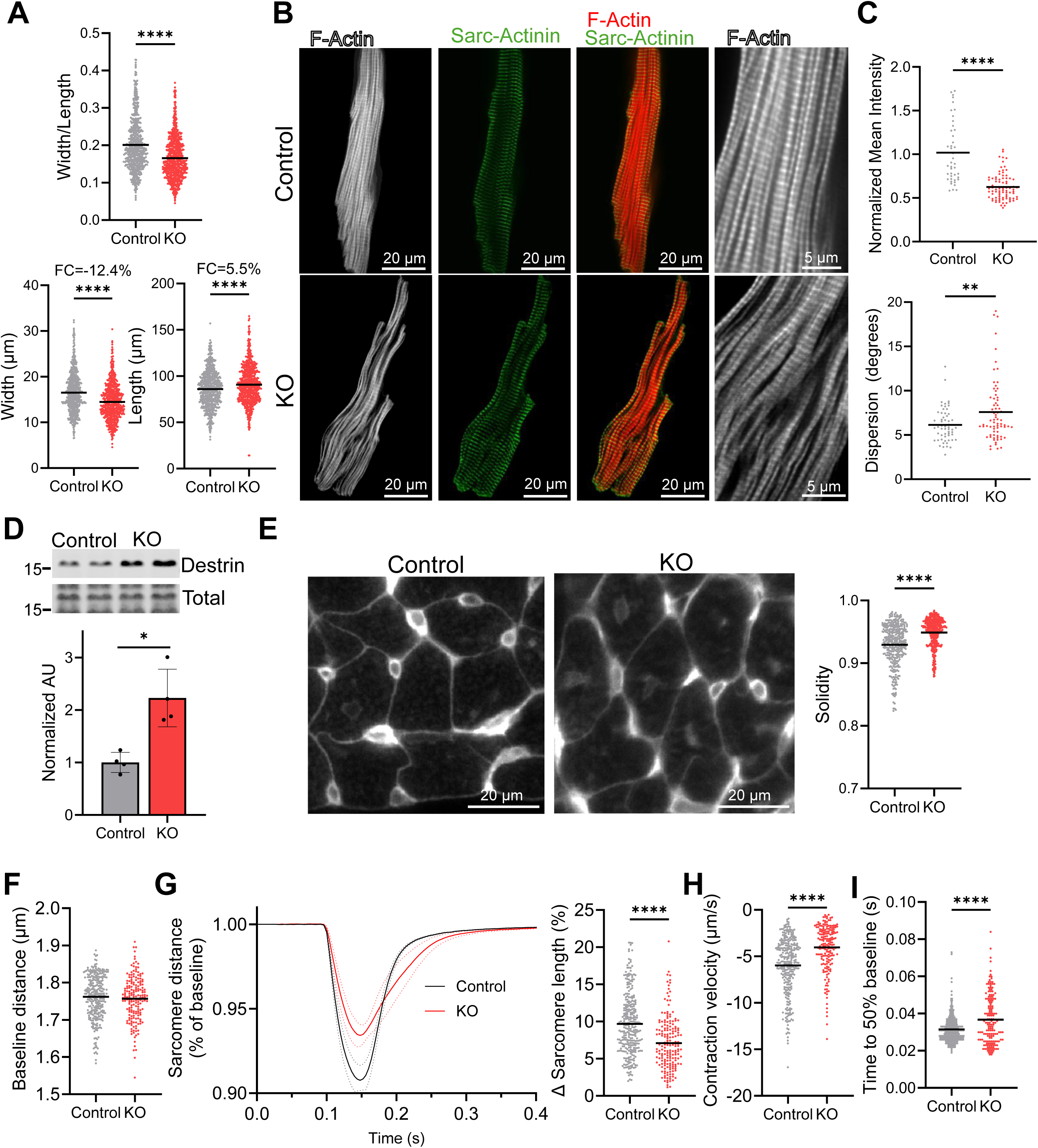
icsPPARαKO cardiomyocytes exhibit actin disassembly and contractile dysfunction. (A) Aspect ratio (width/length) and width and length measurements of control and icsPPARαKO isolated cardiomyocytes (n=8, ∼100 cells per heart). (B) Representative fluorescent microscopy images of control and icsPPARαKO isolated cardiomyocytes, stained for F-actin and sarcomeric actinin. (C) Quantification of F-actin dispersion by Fourier Transform (top) and mean fluorescent intensity (bottom) in control and icsPPARαKO isolated cardiomyocytes (n=3 hearts, ∼20 cells per heart). (D) Representative immunoblot and quantification of destrin protein levels in control and icsPPARαKO hearts (n=4). (E) Representative wheat-germ albumin (WGA) staining and quantification of cardiomyocyte mitotic rounding by WGA solidity measurements in control (n=4) and icsPPARαKO (n=5) hearts (>90 cells per heart across 3 sections). (F) Diastolic sarcomere distance, (G) average relative sarcomere distance following stimulation and quantification of change in sarcomere length, (H) contraction velocity (I) and time to 50% baseline of control (n=7 hearts) and icsPPARαKO (n=5 hearts) isolated cardiomyocytes (20-50 cells per heart). * p<0.05, ** p<0.01, *** p<0.001, and *** P<0.0001 by two-tailed t-test.

Actin remodeling occurs early in cardiomyocyte cell cycle^25^ with actin cytoskeleton genes enriched in cells transitioning through the G1/S phase boundary.^26^ When dedifferentiation is induced in adult cardiomyocytes, the actin depolymerizing factor destrin is upregulated alongside a gradual loss of sarcomeric structure.^27^ Notably, destrin protein levels were increased in icsPPARαKO hearts (Figure 2D). Additionally, actin plays an important role in mitotic rounding necessary for spindle assembly^28^ and has been observed in YAP overexpression models of cardiomyocyte cell cycle activity.^26^ The cardiomyocyte rounding index of solidity was increased icsPPARαKO hearts (Figure 2E), further supporting an early structural phenotype of cardiomyocyte cell cycle reentry. The observed cytoskeletal disruption of actin led us to assess isolated cardiomyocyte contractility by measuring sarcomere shortening. While diastolic sarcomere distances were unchanged (Figure 2F), cardiomyocytes isolated from icsPPARαKO hearts demonstrated reduced sarcomere shortening (Figure 2G). Additionally, contractility rates were reduced (Figure 2H) and relaxation times were prolonged (Figure 2I) compared to controls. These findings suggest that while the observed disruption in F-actin organization does not impact z-disk integrity at baseline, early disassembly impacts maximal force transmission and proper cross-bridge cycling at the cellular level.

The sarcomeric and cell morphological changes in icsPPARαKO cardiomyocytes strongly suggested that the cells are entering a dedifferentiated state poised for cell cycle reentry. To further explore this possibility, RNA-seq was performed on isolated cardiomyocytes from control and icsPPARαKO one week post-tamoxifen. Analysis of downregulated pathways using KEGG and Cellular Components (Figure S3A) indicated similar gene program changes as observed in the whole heart (Figure 1B). Interestingly, pathway analysis revealed enrichment in the regulation of muscle contraction and cell population proliferation (Figure 3A). Individual gene changes within these pathways exhibited several clusters related to skeletal muscle contraction, proliferation, and canonical cardiomyocyte dedifferentiation signatures (N*ppa, Nppb)* (Figure 3B). While skeletal contractile isoform genes such as *Acta1* are associated with cardiomyocyte fetal shifts, the expression of *Tnnt1*, *Myl1* and *Mybpc2* suggests some skeletal muscle reprogramming recently associated with changes in cardiomyocyte maturation^29^ may be occurring. Notably, an upregulation of G1/S phase checkpoint regulators was also noted including *Ccnd2* (cyclin D2) and *Uhrf1* consistent with cell cycle reentry and progression as many cardiomyocytes arrest at this checkpoint following birth.^30^ In addition, Rb phosphorylation was increased in icsPPARαKO isolated cardiomyocytes (Figure S3B). Rb phosphorylation is regulated by cyclin D2 and serves as a gatekeeper of S phase,^31^ indicating G1/S phase transition following PPARαKO.

**Figure 3:**
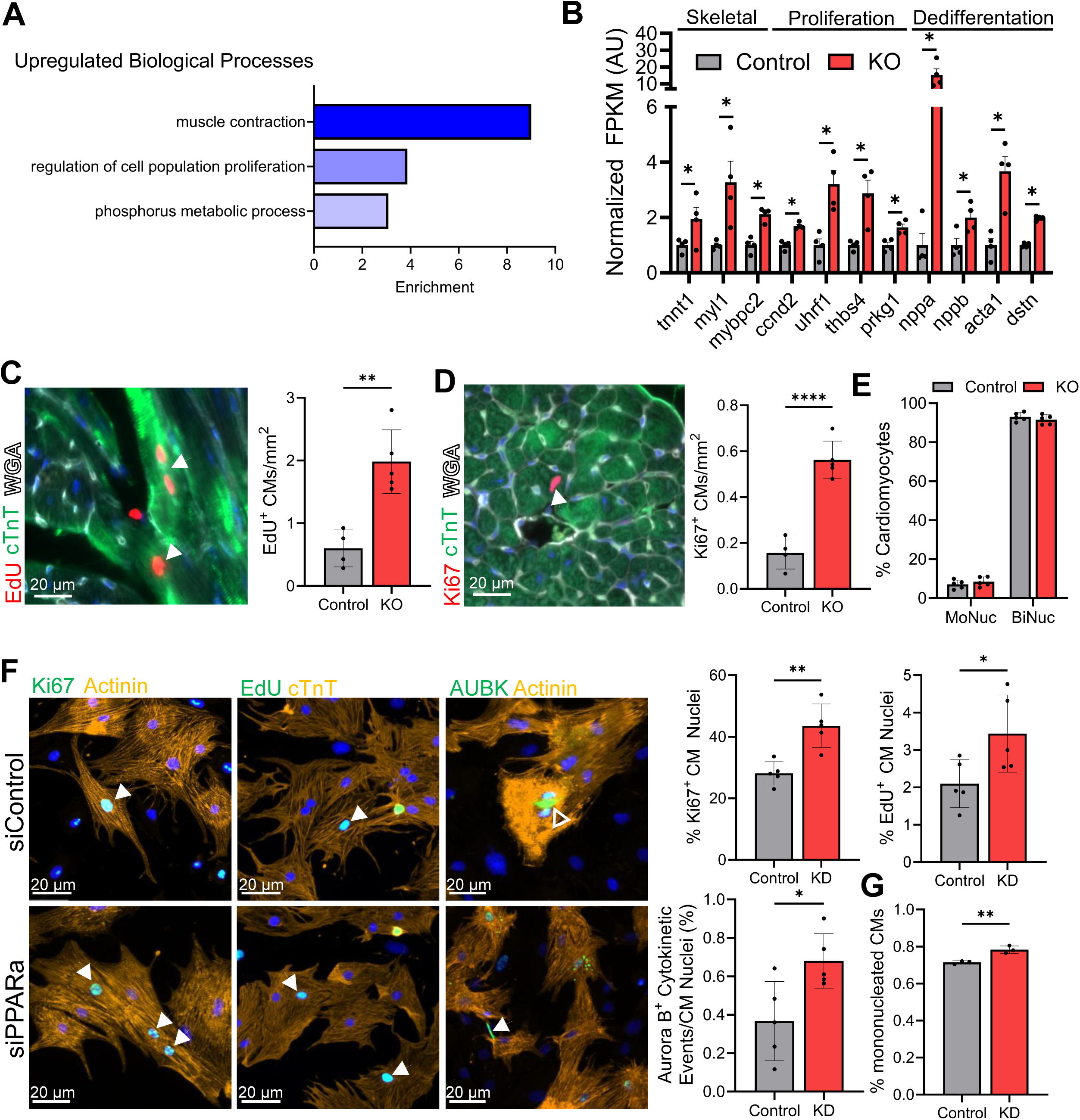
PPARα loss of function induces cardiomyocyte cell cycle reentry. (A) Biological process pathway analysis showing upregulated genes in icsPPARαKO compared to control in isolated cardiomyocyte RNA-seq 7 days post TAM (n=4 hearts). (B) Skeletal muscle, proliferation and dedifferentiation significant gene signature changes from isolated cardiomyocyte RNA-seq. Representative fluorescent microscopy of icsPPARαKO cardiac histology cardiomyocyte (C) EdU incorporation (red) and (D) Ki67^+^ staining (red) and quantification from control (n=4) and icsPPARαKO (n=5) hearts. (E) Relative nucleation status (mononuclear versus binuclear) of control and icsPPARαKO isolated cardiomyocytes (n=5 hearts, >100 CMs per heart). (F) Representative fluorescent microscopy and quantification of Ki67^+^, EdU^+^ cardiomyocytes and cardiomyocytes undergoing AuroraB^+^ karyokinetic (open arrow) and cytokinetic (closed arrow) events in control or PPARα siRNA-treated neonatal rat ventricular myocyte (NRVM) culture (n=5 independent experiments, >1,500 CMs per replicate for cell cycle markers). (G) Quantification of percent mononucleated cardiomyocytes in control or PPARα siRNA-treated (KD) NRVM culture (n=5 independent experiments, >200 CMs per replicate). * p<0.05, ** p<0.01, *** p<0.001, and *** P<0.0001 by two-tailed t-test.

To directly assess cardiomyocyte cell cycle reentry and passage through the G1/S checkpoint, 2-month old control and icsPPARαKO mice were administered daily EdU injections to track S phase activity. Ki67 expression was also used as a marker for general cell cycle activity. PPARαKO hearts exhibited increased cardiomyocyte EdU incorporation (Figure 3C) and Ki67 expression (Figure 3D) compared to controls. Despite this increase in cell cycle activity, total cardiomyocyte number was unchanged in icsPPARαKO hearts (Figure S3C), suggesting that these cells are not undergoing robust cytokinesis. During development, binucleated cardiomyocytes are the product of premature cell cycle exit at G2/M following karyokinesis but prior to cytokinesis.^15^ A shift in nucleation status distribution can indicate karyokinetic events in the absence of cytokinesis or binucleated cardiomyocytes progressing through cytokinesis. The percentage of mononucleated and binucleated cardiomyocytes was also unchanged in icsPPARαKO hearts (Figure 3E). Together, these results suggest postnatal loss of PPARα is sufficient to drive cardiomyocyte structural dedifferentiation and cell cycle reentry through S phase but that the cells are unable to proceed beyond additional checkpoints. While these findings do not rule out low-level cytokinetic events, additionally stimuli may be necessary to induce robust proliferation in adult cardiomyocytes.

Given the structural and signaling barriers that limit adult cardiomyocyte proliferation in many regenerative models, we chose to assess loss of PPARα in a more permissive cell cycle state. Early neonatal cardiomyocytes retain a proliferative capacity and re-enter the cell cycle following injury to regenerate cardiac tissue.^32–34^ In culture, neonatal rat ventricular myocytes (NRVMs) similarly undergo low levels of cell cycle activity. To further explore whether loss of PPARα can promote cardiomyocyte proliferation in this context, an siRNA knockdown-approach was utilized to target PPARα in NRVMs. Significantly reduced expression of PPARα and several PPARα-regulated genes identified from RNA-seq (Figure S1A) was confirmed 3 days after siPPARα transfection (Figure S3D), indicating functional downregulation of PPARα was achieved in our PPARα knockdown (KD) model. Following knockdown, NRVMs were probed for Ki67, EdU incorporation and Aurora B kinase staining (Figure 3F). Aurora B kinase clusters at the chromosome midzone during mitosis and symmetrically spans the entire midbody while cardiomyocytes undergo cytokinesis.^35^ After successful abscission, the Aurora B kinase positive midbody connecting two daughter cells remains and serves as a temporary marker for cells that have undergone cytokinesis. Ki67 staining, EdU incorporation and Aurora B kinase cytokinetic events were all increased in PPARαKD cardiomyocytes. Additionally, the fraction of mononucleated cardiomyocytes was increased with PPARαKD (Figure 3G), supporting cardiomyocytes that favor cytokinesis as opposed to premature cell cycle exit. These findings confirm that loss of PPARα function poises the postnatal cardiomyocyte for proliferation in the proper permissive context.

### Loss of PPARα reduces remodeling and dysfunction following ischemic injury

In addition to the neonatal state, injurious ischemic or hypoxic insults have been shown to enhance postnatal cardiomyocyte proliferation in the proper context.^36,37^ Cardiomyocyte cell cycle reentry following ischemic injury has also been shown to exert protection against acute ischemic insult as well as the chronic dysfunction and remodeling that leads to heart failure.^38^ To determine whether icsPPARαKO promotes cell cycle reentry following ischemia, control and icsPPARαKO mice subjected to myocardial infarction (MI) were administered EdU prior to analysis 4 weeks post-injury (Figure 4A). Cardiomyocyte EdU incorporation was increased in icsPPARαKO cardiac sections compared to controls (Figure 4B). This increase was not observed within the remote region (Figure S4A), suggesting cell cycle activity is enhanced only within the ischemic regions. These findings indicate that ischemia further promotes cell cycle reentry in icsPPARαKO hearts. Despite increased cell cycle activity, cardiac dilation and dysfunction (Figure S4B) were unchanged following MI in icsPPARαKO mice compared to controls. While there was no difference in abnormal wall motion (Figure S4C), increased heart weight following MI was blunted with icsPPARαKO (Figure S4D). Similarly, peri-infarct cardiomyocyte cross-sectional area was reduced in KO hearts (Figure S4E). These findings suggest that loss of icsPPARαKO reduces cardiomyocyte hypertrophy following injury, possibly due to cells committing to cell cycle reentry as opposed to compensatory growth pathways.

**Figure 4:**
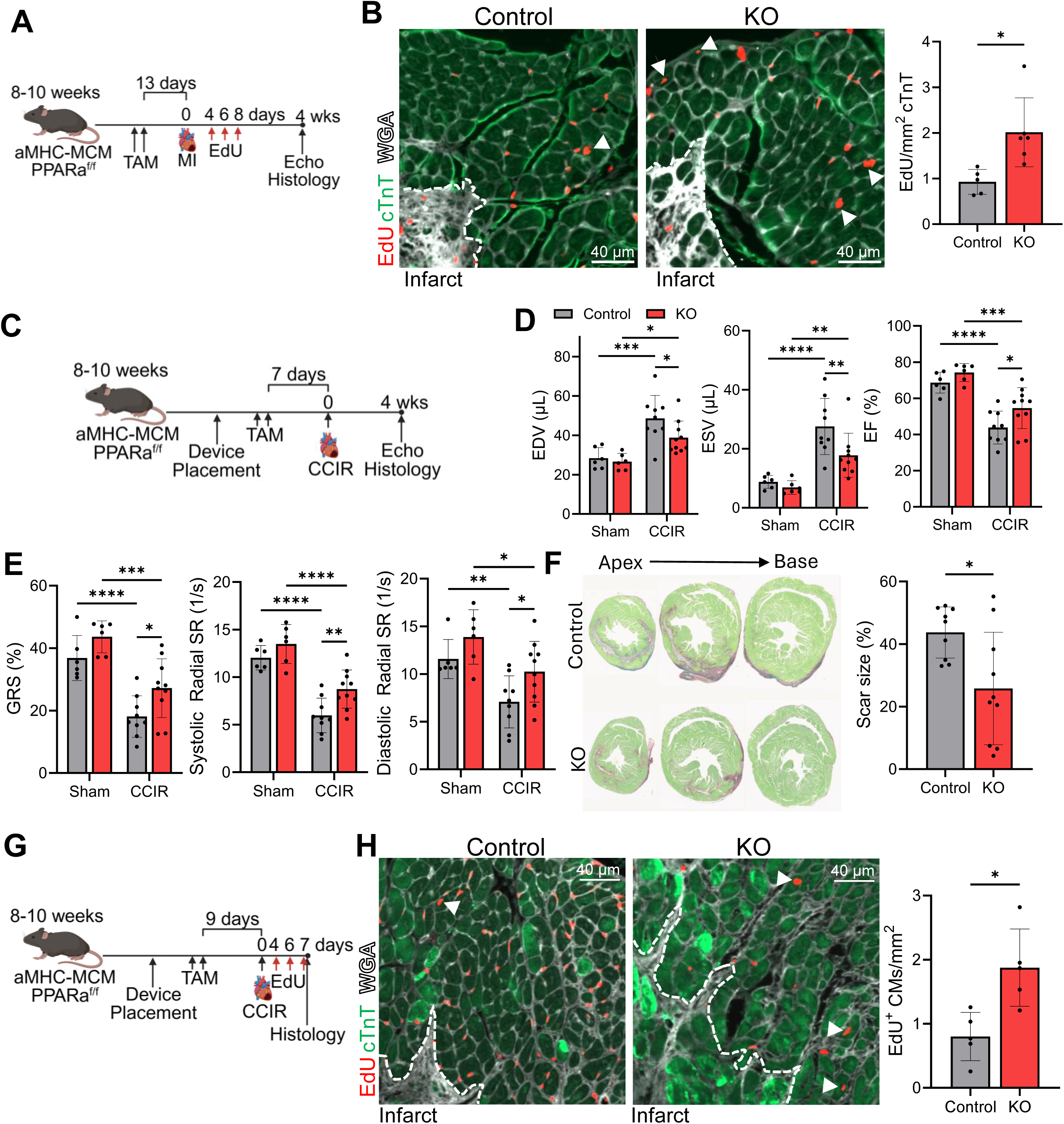
Postnatal PPARαKO reduces dysfunction and remodeling following ischemic injury and promotes cell cycle reentry. A) Schematic of myocardial infarction (MI) model by ligation of the left anterior descending artery and EdU administration. (B) Representative fluorescent microscopy of post-MI peri-infarct cardiomyocyte EdU incorporation and quantification from control (n=5) and icsPPARαKO (n=6) hearts. (C) Schematic of closed-chest ischemia reperfusion (CCIR) ischemic injury model. Echocardiographic measurements of (D) end-diastolic and end-systolic cardiac volumes (EDV, ESV), ejection fraction (EF) and (E) global radial strain (GRS) and systolic and diastolic strain rates (SR) of control and icsPPARαKO hearts 4 weeks following sham or CCIR surgery. (n=6 control sham, n=6 icsPPARαKO sham, n=9 control CCIR, n=10 icsPPARαKO CCIR). (F) Representative cardiac Picosirius red staining and quantification of mid-line scar size of control (n=9) and icsPPARαKO (n=10) hearts 4 weeks following CCIR. (G) Schematic of EdU administration following CCIR. (H) Representative fluorescent microscopy of post-CCIR peri-infarct cardiomyocyte EdU incorporation and quantification from control (n=5) and icsPPARαKO (n=5) hearts. * p<0.05, ** p<0.01, *** p<0.001, and *** P<0.0001 by two-tailed t-test (B, F, H) or two-way ANOVA (D, E).

Due to the severity and variability of infarct size with MI injury, the quantitative impact of PPARαKO on post-ischemic remodeling may be difficult to assess with this model. Therefore, we turned to a closed chest ischemia-reperfusion (CCIR) injury model to further assess the potential impact of PPARα deficiency in the context of ischemic injury (Figure 4C). In addition, compared to the irreversible occlusion model of an MI, CCIR recapitulates the physiology of human disease after blood flow is restored at intervention, and reduces surgical inflammation that can confound cardiomyocyte cell cycle activity changes. Echocardiography measurements at 4 weeks post-surgery demonstrated a significant reduction in left ventricular dilatation and dysfunction following CCIR in the icsPPARαKO mice compared to controls (Figure 4D). Additionally, strain analysis indicated increased ventricular global and radial strain rates in the icsPPARαKO group (Figure 4E), further supporting improved contractile function with icsPPARαKO. Postnatal loss of PPARα also improved wall motion (Figure S4F) and decreased scar size (Figure 4F) following ischemia-reperfusion. Similar to the MI model, cardiomyocyte EdU incorporation was increased in icsPPARαKO cardiac sections within the first week following ischemia-reperfusion (Figure 4G, H). Notably, the cell cycle activity clustered peri-infarct and was rarely observed in the remote region (Figure S4G), suggesting ischemia may induce a second wave of cell cycle reentry with icsPPARαKO. Together, these findings indicate that following ischemia-reperfusion injury, postnatal loss of PPARαKO enhances cell cycle activity and is associated with decreased pathological remodeling and improved cardiac function.

### Enhanced glucose uptake and glycolytic metabolism are necessary for cardiomyocyte cell cycle reentry with PPARα loss of function

To better understand the metabolic mechanisms that induce cardiomyocyte cell cycle reentry with loss of PPARα function, we explored whether a “fetal” metabolic shift to glucose utilization occurs in icsPPARαKO hearts. To address this, in vivo isotope tracing studies were performed to track uniformly-labeled [U^13^-C_6_]-glucose incorporation into the cardiac TCA cycle (Figure 5A). Under steady-state conditions, systemic glucose turnover was unchanged in fed icsPPARαKO mice (Figure 5B) with 12% labeling of circulating glucose (Figure 5C). ^13^C labeling of M+2 citrate and malate and the associated amino acid glutamate was increased in icsPPARαKO, indicating increased relative glucose-derived fuel utilization compared to other unlabeled inputs such as fatty acids. In addition, increased M+1 reflects enhanced intermediate labeling after multiple turns of the labeled TCA cycle intermediates.

**Figure 5:**
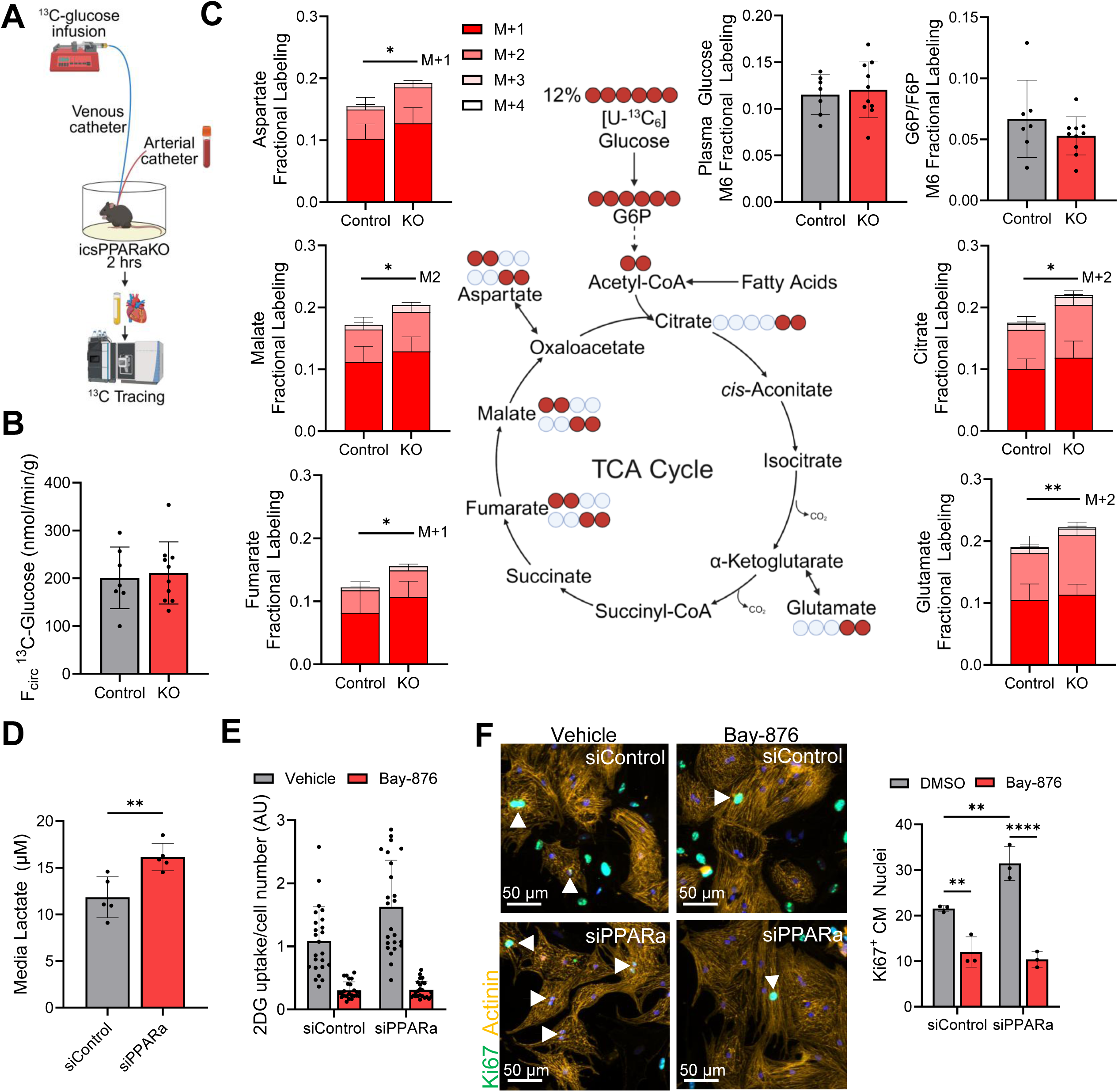
Glycolytic remodeling with loss of PPARα regulates cardiomyocyte cell cycle activity. (A) Schematic of in vivo ^13^C-glucose incorporation in icsPPARαKO adult mice 7 days post TAM, cardiac and plasma collection and analysis. (B) Steady-state circulating fractional ^13^C-glucose labeling and (C) cardiac fractional ^13^C-glucose labeling of TCA cycle intermediates in control (n=7) and icsPPARαKO (n=10) mice. (D) Media lactate levels from control or PPARα siRNA treated NRVMs (n=5 independent experiments). (E) 2DG uptake normalized to viable cell number in control or PPARα siRNA treated NRVM culture, with vehicle or Glut1 inhibitor Bay 876 (20 μM) treatment. (n=4 independent experiment, 6 technical replicates per experiment). (F) Representative fluorescent microscopy and quantification of Ki67^+^ cardiomyocytes in control and PPARα siRNA knockdown NRVMs treated with vehicle or Bay 876 (20 μM). (n=3 independent experiments, >1,000 CMs per replicate). * p<0.05, ** p<0.01, *** p<0.001, and *** P<0.0001 by two-tailed t-test (B-D) or two-way ANOVA (E, F).

Targeted quantitative metabolomics of heart tissue was also conducted to assess changes in specific metabolite pool sizes. This analysis revealed a decrease in TCA cycle intermediates citrate, succinate, fumarate and malate, with an increase in glutamate levels (Figure S5A, S5B). Concurrently, as described above, the relative contribution by glucose is enhanced within the TCA cycle with shunting to glutamate synthesis. Enhanced amino acid biosynthesis in the icsPPARαKO heart is further suggested by increased glycine levels, a metabolite also derived from glycolysis. Phenylalanine levels were also increased along with trending increases in branched-chain amino acids isoleucine and leucine, suggesting decreased catabolism. The ^13^C-glucose tracing also revealed increased TCA carbon contribution to aspartate (Figure 5C). Together, these findings indicate that PPARα deficiency results in a cardiomyocyte fuel metabolic reprogramming including increased relative glucose utilization and amino acid accumulation that may support cellular growth required for the observed cardiomyocyte cell cycle activity.

We next sought to assess the impact of PPARα deficiency on glucose uptake and glycolysis using primary cardiomyocyte culture. PPARαKD in NRVMs increased media lactate levels (Figure 5D), indicative of enhanced glycolysis. 2DG uptake was also increased in PPARα-deficient NRVMs (Figure 5E). Interestingly, Glut1 (*Slc2a1*), the dominant glucose transporter in neonatal cardiomyocytes, was increased in icsPPARαKO hearts (Figure S5C), suggesting a broader rewiring of glucose metabolism that includes uptake. Glut1, has been shown to promote neonatal cell cycle activity following injury and reduce scarring.^39,40^ Interestingly, Glut1 protein expression was increased in icsPPARαKO hearts (Figure S5C), suggesting a broader rewiring of glucose metabolism that includes uptake. Furthermore, the Glut1-specific inhibitor Bay-876 abolished PPARαKD-enhanced glucose uptake in NRVMs, (Figure 5E) indicating a role of Glut1 in enhanced glucose metabolism with PPARα loss-of-function. To determine whether enhanced glucose uptake is required for PPARαKD-induced cell cycle activity, control and PPARα siRNA-treated NRVMs were treated with Bay-876 and analyzed for cell cycle markers. Glut1 inhibition completely blocked PPARαKD-induced cardiomyocyte cell cycle activity as evidenced by Ki67 staining (Figure 5F) and EdU incorporation (Figure S5D). Baseline cell cycle activity by Ki67 was also blunted with Glut1 inhibition. Taken together, our results suggest that PPARα-mediate metabolic reprogramming can change cardiomyocyte differentiation status, enhancing cell proliferative activity?

### Oxidative pentose phosphate pathway flux is sufficient to drive cardiomyocyte proliferation

The stable isotope results coupled with the Glut1 loss-of-function data indicated that increased cardiomyocyte glucose uptake is necessary for cell cycle reentry with PPARα deficiency. We next sought to determine the role of specific downstream glucose metabolic pathways involved in this mechanism. As an initial step, targeted metabolomics was performed to probe glycolytic and pentose phosphate pathway (PPP) intermediates (Figure 6A). D-sedoheptulose-7-phosphate, a PPP intermediate strongly associated with neonatal cardiac metabolism (Figure S6A), was upregulated in icsPPARαKO hearts (Figure 6A). The PPP serves multiple functions including redox homeostasis via NADPH generation and ribose synthesis for *de novo* nucleotide production. Interestingly, pyrimidine nucleotide precursors CDP, CMP, UDP and UMP were also upregulated in the icsPPARαKO hearts with trending increases in GDP and GMP (Figure 6B). Additionally, NADP^+^ levels were reduced by over 50% compared to controls, suggesting consumption via increased PPP flux. Together, these results suggest enhanced flux through the PPP in icsPPARαKO hearts.

**Figure 6:**
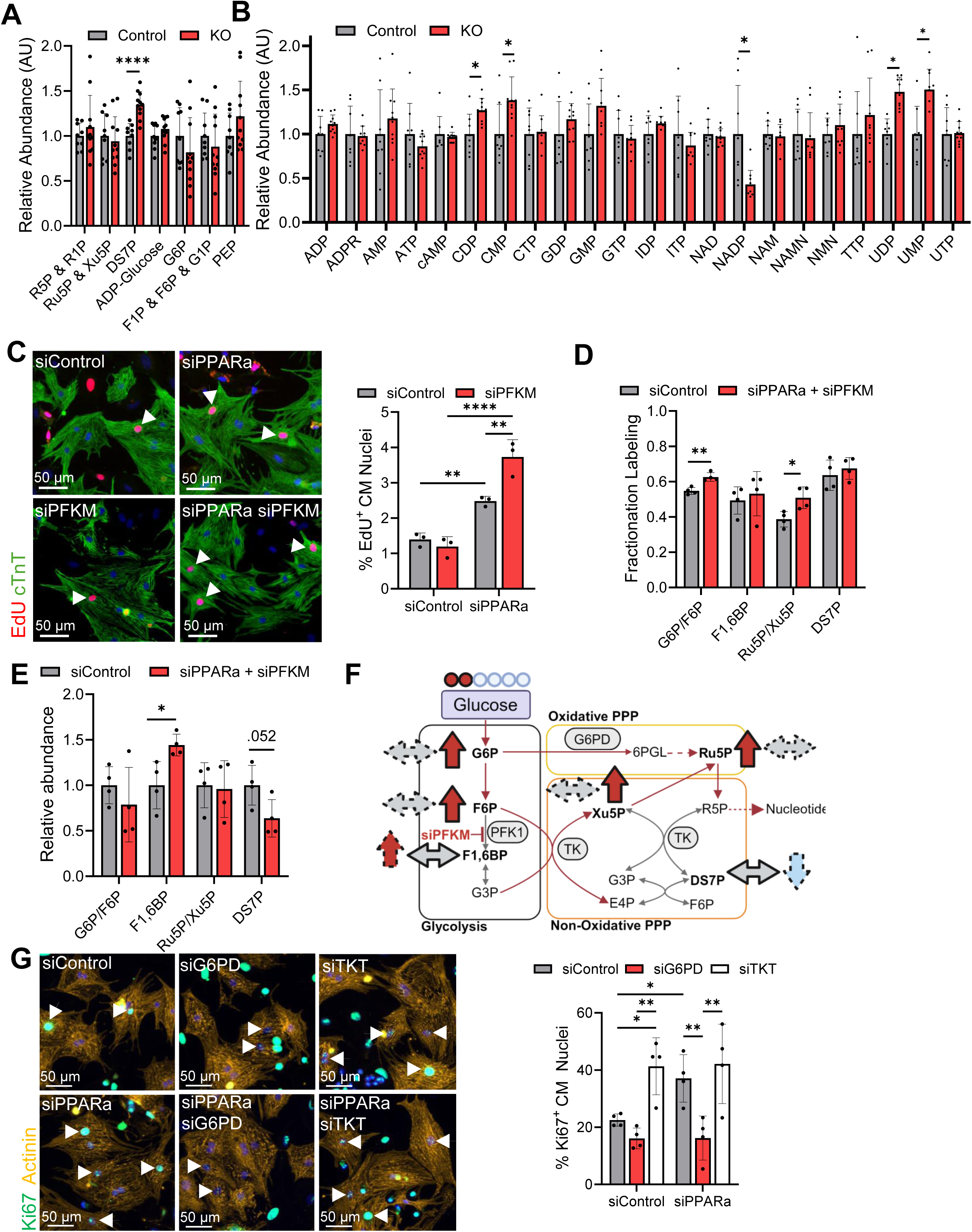
Pentose phosphate pathway flux drives cardiomyocyte cell cycle reentry. (A) Relative abundance of glycolytic and pentose phosphate pathway (PPP) intermediates in control (n=9) and icsPPARαKO (n=11) hearts. (B) Relative abundance of nucleotides in control (n=8) and icsPPARαKO (n=10) hearts. (C) Representative fluorescent microscopy and quantification of EdU^+^ cardiomyocytes in control, PPARα, PFKM, and PPARα + PFKM siRNA treated NRVMs. (n=3 independent experiments, >1,500 CMs per replicate (D) Steady-state [1,2-¹³C₂]-glucose total fractional labeling and (E) relative abundance (normalized to median peak height of total metabolites) of glycolytic and PPP intermediates in control and PPARα + PFKM siRNA treated NRVMs (n=2 biological replicates, 2 technical replicates per experiment). (F) Schematic of ^13^C-glucose fractional labeling (solid arrows) and pool size changes (dashed arrows) in glycolysis and the PPP with PPARα + PFKM siRNA knockdown in NRVMs. (G) Representative fluorescent microscopy and quantification of Ki67^+^ cardiomyocytes in control and PPARα siRNA knockdown NRVMs treated with G6PD and TKT siRNA. (n=4 independent experiments, >300 CMs per replicate). * p<0.05, ** p<0.01, *** p<0.001, and *** P<0.0001 by two-tailed t-test (A, B, D, E) or two-way ANOVA (C, G).

The PPP has been associated with cancer cell proliferation and survival,^41^ though its role in cardiomyocyte proliferation has not been deeply explored. First, we assessed the impact of increasing PPP flux in PPARα-deficient cardiomyocytes by targeting the muscle isoform of phosphofructokinase (PFKM) via siRNA in NRVMs. PFK regulates a key glycolytic node that sits immediately downstream of the PPP branch point, catalyzing the formation of F1,6BP from F6P. PFKM repression has been shown to enhance PPP flux^42^. While loss of PFKM alone did not impact baseline cell cycle activity, PFKM KD with PPARαKD had a synergistic effect, further enhancing NRVM cell cycle activity beyond PPARαKD alone (Figure 6C, S6B-C). These findings further suggest that enhanced PPP flux contributes to increased cardiomyocyte cell cycle activity in the context of PPARα loss of function.

To directly assess PPP flux with PPARα and PFKM loss of function, [1,2-^13^C_2_]-glucose tracing studies were performed in NRVMs (Figure S6D). PPARα and PFKM siRNA KD increased both G6P/F6P and Ru5P/Xu5P fractional labeling (Figure 6D), though relative abundance of these metabolite pools (Figure 6E) were unchanged. These findings indicate an increase in glucose contribution to upper glycolysis that is siphoned into the PPP intermediates Ru5P/Xu5P. Stable Ru5P/Xu5P pool sizes indicate that these glucose carbons are likely contributing to synthesis of a downstream metabolite such as the observed pyrimidine precursors increased with PPARαKO (Figure 6B). Additionally, while DS7P fractional labeling was unchanged, absolute DS7P levels trended down (Figure 6E). This contrasts with the increased DS7P levels observed in PPARαKO hearts. DS7P is thought to serve as a metabolic rheostat^43^ or reservoir for ribose synthesis^44^ and this discrepancy may reflect differences in downstream nucleotide demand in the neonatal versus adult cardiomyocyte. Interestingly, absolute levels of F1,6BP were enhanced with PPARα and PFKM KD while fractional labeling was unchanged. This was surprising, given that F1,6BP is the product of PFKM activity. These findings, in tandem with increased glucose contribution upstream, suggest a possible compensatory increase in F1,6BP synthesis that is not accommodated by lower glycolysis/glucose oxidation. This suggests a “traffic jam” that may drive the observed increase in glucose carbons into the PPP by mass action, possibly supporting nucleotide synthesis (Figure 6F).

M+1 labeling of either Ru5P/Xu5P or DS7P reflects OxPPP flux (Figure S6D). Glucose carbons can also enter the PPP via F6P/G3P and nonoxidative PPP (NonOxPPP) activity to generate M+2 Ru5P/Xu5P. Within nonOxPPP, significant carbon scrambling occurs due to the bidirectional nature of the pathway. Thus, while M+2 labeling of the NonOxPP intermediate DS7P can occur from both NonOx and OxPPP activity, M+3 labeling indicates convergence of the two pathways. Isotopologue analysis of metabolites (Figure S6E) revealed an increase in G6P/F6P M+2 labeling with PPARα and PFKM KD that is not observed in F1,6BP, consistent with inhibition of PFKM. Additionally, both OxPPP and NonOxPPP glucose carbon flux in the direction of ribose synthesis are represented in Ru5P and DS7P in NRVMs, suggesting both pathways are active. Therefore, we next set out to determine whether OxPPP or NonOx PPP activity is necessary for cell cycle entry driven by PPARα loss of function. This was accomplished by targeting either glucose-6-phosphate dehydrogenase (G6PD), the OxPPP rate-limiting enzyme in the OxPPP pathway, or transketolase (TKT), a key NonOxPPP enzyme, by siRNA knockdown in NRVMs (Figure 6F, S7A). While G6PD KD did not significantly impact baseline NRVM cycling, G6PD downregulation completely abolished the enhanced cell cycle activity following PPARαKD (Figure 6G, S7B). Surprisingly, TKT KD did not reduce the PPARαKD effect. Moreover, TKT KD enhanced baseline NRVM cell cycle activity similar to but independent of PPARαKD alone, suggesting that NonOxPPP flux is not only dispensable for cell cycle activity with PPARαKD, but may be inhibitory to cardiomyocyte proliferation. Given this unexpected de novo increase in NRVM cell cycle activity with loss of TKT function, we assessed cardiomyocyte proliferation by Aurora B kinase staining. Loss of TKT enhanced cardiomyocyte cytokinesis in a G6PD-dependent manner (Figure S7C). These findings indicate that independently targeting the PPP is sufficient to drive cardiomyocyte proliferation, possibly via streamlining OxPPP flux. Together, these results indicate that PPP flux is required for PPARαKD cardiomyocyte cell cycle activity and sufficient to induce CM proliferation.

### PPARαKO signals stabilization of the cell cycle regulator TAZ, independent of YAP

Cell cycle reentry from quiescence requires a coordinated cellular signaling cascade. In cardiomyocytes, metabolic-induced cell cycle activity has commonly been attributed to epigenetic modifications that trigger reentry at a gene expression level.^45^ While we do observe some cell-cycle related gene expression changes in PPARαKO isolated cardiomyocytes (Figure 3A, B), the scale does not reflect that of a broad change in histone modifications. Thus, we asked whether cell cycle reentry may be instead driven by post-translational signaling mechanisms downstream of metabolic shifts. To explore this notion, a reverse-phase protein array (RPPA) was performed on icsPPARαKO isolated cardiomyocytes. RPPA has proven to be a powerful, antibody-based semi-targeted signaling screen platform commonly utilized by the cancer field.^46^ Thus, many of the 500+ proteins and phosphoproteins within the panel are relevant to cell cycle activity. RPPA revealed a number of upregulated and downregulated proteins and phosphoproteins in PPARα-deficient cardiomyocytes (Figure S8A), many of which can be attributed to activation of the IGFR1 signaling cascade (Figure 7A). These include phosphorylation of the tyrosine kinase receptors IGFR1 and cMET, increased levels of IRS1 and downregulation of inhibitory signals PTEN, SHP2, GRB2 and p38.

**Figure 7:**
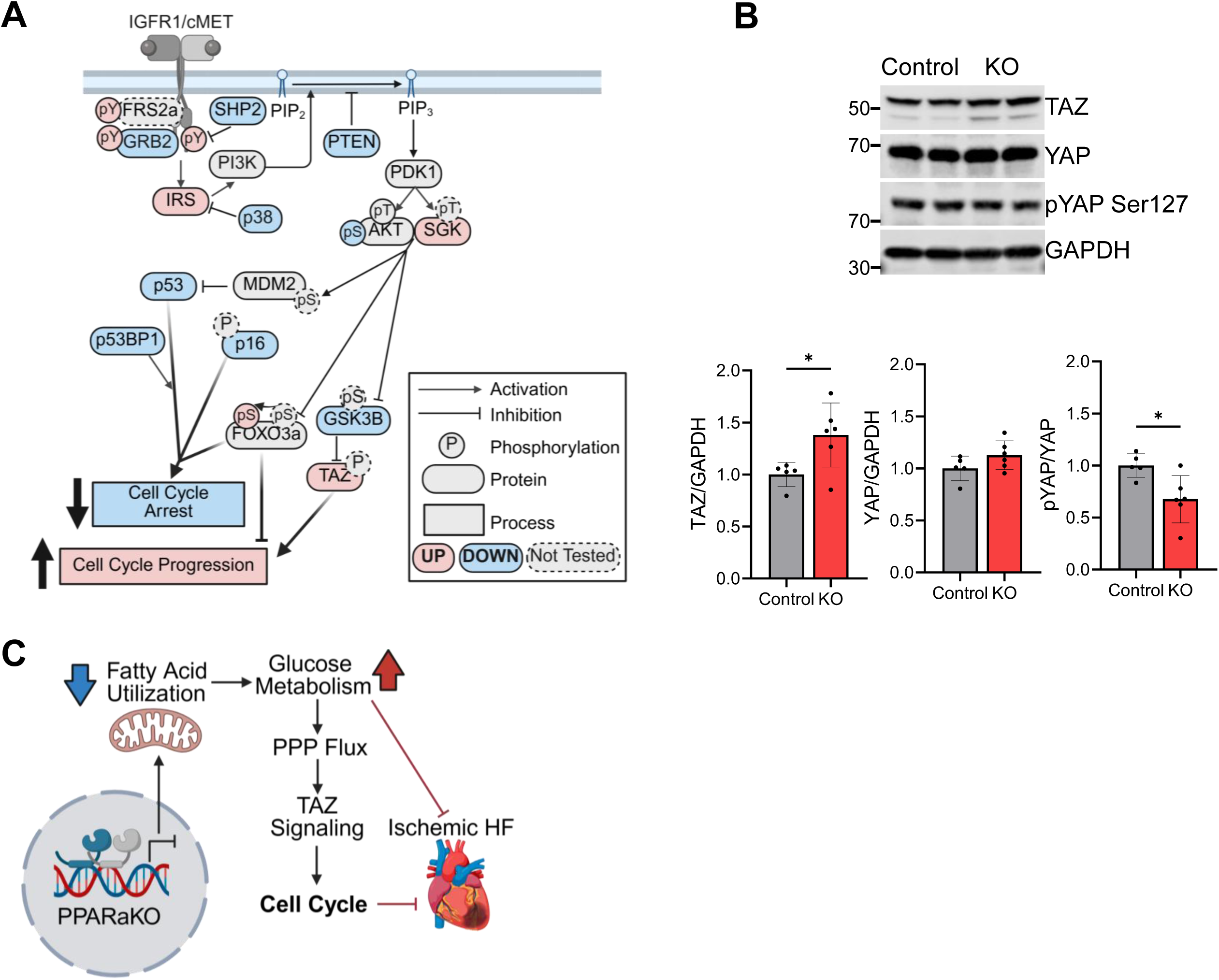
TAZ is induced in icsPPARαKO cardiomyocytes. (A) Schematic of IGFR1/SGK-related protein and phospho-protein changes by reverse phase protein array (RPPA) in controls and icsPPARαKO isolated cardiomyocytes. (B) Representative immunoblot and quantification of TAZ, YAP and YAP serine 127 phosphorylation in control (n=4) and icsPPARαKO (n=5) hearts. (C) Proposed mechanism of cell cycle reentry and protection against ischemic heart failure in postnatal PPARαKO cardiomyocytes. Metabolic reprogramming of fatty acid utilization and glucose metabolism promotes enhanced PPP flux to drive IGFR1 signaling for TAZ stabilization, a regulator of cell cycle reentry. Cardiomyocyte dedifferentiation, including cell cycle reentry and enhanced glucose metabolism may serve as a protective mechanism against ischemic heart failure. * p<0.05, ** p<0.01, *** p<0.001, and *** P<0.0001 by two-tailed t-test.

Interestingly, while the signaling footprint of upstream AKT activation is enhanced, AKT phosphorylation at Ser473 is markedly decreased (Figure S8A). This could be due to feedback mechanisms such as PHLPP1 that dephosphorylate AKT at Ser473.^47^ Instead, SGK, a AGC serine/threonine kinase closely related to AKT is upregulated. SGK has been shown to have significant functional overlap with AKT and can compensate when AKT is inhibited.^48^ Downstream of SGK activation are marked signatures of decreased cell cycle arrest including decreased p53, p53BP1 and p16 levels and increased inhibitory phosphorylation at FOXO3a pSer318/321. Thus, activation of SGK could relieve an inhibitory block and be permissive for cardiomyocyte cell cycle reentry with PPARα loss-of-function.

Notably, the RPPA results indicated an increase in TAZ levels, a transcriptional regulator that directly modulates cell cycle genes to promote G1/S phase transition.^49^ Like its paralog YAP, TAZ is primarily regulated by nuclear trafficking via Hippo signaling. YAP has been well characterized as a regulator of cardiomyocyte proliferation, and while TAZ has been shown to have significant functional overlap with YAP, its role in the heart has not been well-characterized. Canonically, LATS kinases of the Hippo pathway phosphorylate both YAP and TAZ to promote cytoplasmic retention.^50^ During G1 phase, Hippo signaling is inactivated and YAP/TAZ accumulate in the nucleus where they serve as transcriptional coactivators of TEAD to regulate DNA replication machinery and expression of G1/S phase transition factors^51^ such as ccnd2^52^ and uhrf1,^53^ genes upregulated in icsPPARαKO cardiomyocytes (Figure 3B). As observed by RPPA, TAZ, but not YAP levels were increased in icsPPARαKO heart tissue, though phosphorylated YAP was decreased (Figure 7B). To determine whether these changes translate to increased nuclear YAP or TAZ, nuclear isolations were performed on control and icsPPARαKO hearts. Nuclear TAZ levels were increased while YAP levels were unchanged (Figure S8B), indicating that TAZ alone may accumulating in the nucleus. Together, these results suggest that TAZ upregulation with PPARα loss of function regulates TAZ nuclear activity and represents a novel mechanism by which metabolic remodeling may trigger CM cell cycle reentry.

## DISCUSSION

Cardiac regeneration to address the global health problem of ischemic heart disease and its complications has been a longstanding but unmet goal.^54^ One approach has been to directly unlock the endogenous cell cycle machinery of cardiomyocytes, which normally become deeply quiescent and lose proliferative capacity following birth. This requires a thorough understanding of the mechanisms that regulate cardiomyocyte cell cycle activity. While the association of metabolic rewiring and proliferation has long been recognized, a role for fuel metabolic reprogramming as a primary driver of cell cycle activity in cardiomyocytes has only recently been implicated.^3^ We set out to determine whether fetal fuel metabolic reprogramming is sufficient to induce the postnatal cardiomyocyte dedifferentiation and cell cycle reentry, and to probe the mechanisms that drive this process. We found that targeting a key transcriptional regulator of postnatal fatty acid utilization enables cardiomyocytes to re-enter the cell cycle at baseline and following ischemic injury, abrogating the progression of ischemic heart failure. Glucose uptake is required and increased PPP flux is necessary and sufficient to induce cardiomyocyte reentry. Additionally, nuclear TAZ is upregulated in PPARαKO hearts and represents a possible cell cycle reentry signaling mechanism. These results suggest a novel metabolic crosstalk between glucose/PPP metabolism and cardiomyocyte cell cycle signaling machinery and identify a new and potentially inducible mechanism to unlock proliferative capacity and protect against ischemic injury (Figure 7C).

We found that PPARα loss of function is cardioprotective in the context of ischemia-reperfusion injury. Our current findings cannot resolve whether this protective effect is due to the dedifferentiated state withstanding the ischemic environment and reperfusion injury or bonafide proliferation generating new cardiomyocytes. Increased cardiomyocyte glycolysis and PPP activity has been associated with cardioprotection through anaerobic ATP generation,^55^ mediating oxidative stress^56^ and mitigating DNA damage.^57^ Additionally, general cell cycle activity and the plasticity of a dedifferentiated cardiomyocyte may have its own protective benefits. Further studies are necessary to parse the exact mechanism of PPARαKO cardioprotection and the role of cardiomyocyte cell cycle reentry. From a translational standpoint, it is tempting to speculate that transient inhibition of PPARα could provide a cardioprotective window that is operative during both the ischemic and post-ischemic periods.

While others have shown that targeting fatty acid oxidation^7^ and oxidative metabolism^9,58,59^ can induce cardiomyocyte cell cycle reentry, a unifying mechanism has not been established. Li et al showed that targeting CPT1B, a rate limiting enzyme that regulates mitochondrial fatty acid import, induced postnatal cardiomyocyte proliferation and regeneration.^7^ The study identified upregulation of alpha-ketoglutarate as a signal for epigenetic regulation to induce cardiomyocyte cell cycle gene reprogramming.^7^ Our approach was aimed at the cardiomyocyte fatty acid utilization shifts that occur following birth by targeting PPARα, a known regulator of postnatal fuel metabolism in heart. Notably, expression *Cpt1b*, a known PPARα gene target, was downregulated in our model but was not significantly changed at the protein level. Additionally, alpha-ketoglutarate was not upregulated. Rather, we found that the observed cell cycle reentry that occurred in PPARαKO cardiomyocytes occurred through the glucose-PPP axis converging on TAZ and other cellular signaling regulators of the cell cycle. It is certainly possible that flux through PPP is also increased with CPT1B KO or that multiple metabolic pathways signal to the cell cycle machinery.

Whereas PPARα is a key regulator of fatty acid utilization, our results demonstrate that increased glucose utilization and associated PPP flux were necessary for cell cycle reentry in postnatal PPARα-deficient cardiomyocytes. The observed increase in glucose utilization in the PPARα-deficient heart likely occurs via a secondary response to reduced FAO. Several models of increased cardiac glucose metabolism have been shown to induce adult cardiomyocyte cell cycle activity, including PKM2^8^ and LDHA over-expression.^60^ Our results indicate that the cardiomyocyte undergoes dedifferentiation with induced loss of PPARα, as evidenced by induction of fetal gene expression, sarcomeric disassembly and increased glucose uptake via Glut1 levels, all in the absence of cardiac dysfunction or remodeling. While fatty acid oxidation deficiency is associated with cardiomyopathy,^61^ normal cardiac function in icsPPARα mice could be due to maintenance of some level of fatty acid oxidation due to other known regulators in the cardiomyocyte such as PPARδ. Additionally, limiting bottlenecking through a broad downregulation of fatty acid utilization pathways alongside compensatory glycolysis may also preserve cardiac function.

We found that increased PPP flux is necessary and sufficient to induce cardiomyocyte cell cycle activity. Interestingly, OxPPP flux has been implicated in PKM2-induced cardiomyocyte cell cycle reentry, though activity was only demonstrated post-MI and PPP activity did not fully account for the cell cycle activity mechanism.^8^ By targeting TKT, a key enzyme within the NonOxPPP, cell cycle reentry was induced in the absence of PPARαKO. These results indicate that increased OxPPP flux is sufficient to activate cell cycle activity in the postnatal cardiomyocyte and provide additional evidence that this mechanism underlies the effects of PPARαKO on cell cycle reentry. In addition, the TKT loss of function studies demonstrate that the NonOxPPP pathway is dispensable for the increase in cell cycle activity. However, it is possible that the NonOxPPP serves as a reservoir for sugar phosphates, buffering OxPPP flux to tune ribose synthesis based on demand.

Our results suggest regulatory crosstalk between glycolytic/PPP reprogramming and the cell cycle machinery. Increased PPP flux may enable cellular proliferation by via increased synthesis of nucleotides, a potentially rate-limiting metabolite in checkpoints for G1/S phase reentry, or changes in NAPDH levels and oxidative stress, which are linked to cell cycle arrest. However, our findings suggest a broader reprogramming event driven by a product of OxPPP metabolism given the observed dedifferentiation signatures and the signaling cascades required to bring cardiomyocytes out of quiescence. While metabolic signaling is commonly linked to epigenetic reprogramming, our studies have identified post-translational SGK signaling and TAZ-specific accumulation as a novel mechanistic link between metabolic reprogramming and cardiomyocyte cell cycle reentry. Crosstalk between specific metabolites and cell cycle signaling has been shown in cancer cells^62^ and there is precedence for the PPP intermediates interfacing with Hippo signaling.^63^ Ribose-5-phosphate levels has been shown to regulate YAP activation via LATS degradation, serving as a possible metabolic checkpoint for YAP signaling under glucose-limiting conditions. However, glycolytic and PPP intermediate signaling in cardiomyocytes has not been well studied and represent a subject of additional exploration.

Lastly, we have discovered a potential link between metabolic reprogramming by PPARαKO and TAZ signaling, independent of YAP. A divergence between YAP and TAZ signaling is uncommon, as nuclear accumulation of both factors is regulated by decreased Hippo signaling and they share significant homology in transcriptional regulation of TEAD. Still, TAZ has a unique N-terminal phosphodegron site that is regulated by GSK3 phosphorylation and targets TAZ for ubiquitination and degradation.^64^ Interestingly, GSK3 can be downregulated by SGK signaling and total GSK3 levels were decreased in our RPPA analysis (Figure S8A). Thus, this TAZ-specific effect may be due to increased TAZ stability via GSK3 repression. While YAP signaling as opposed to TAZ has been extensively characterized as an effector in cardiac development and CM proliferation,^50^ several safeguards exist in the adult CM to suppress YAP function.^65^ Therefore, it is possible that TAZ plays a more important role in postnatal CMs.

## METHODS

### Generation of icsPPARαKO Mouse Model

The *Ppara^fl/fl^* mouse line was generated by engineering loxP sites flanking exon 3, with an FRT-flanked neomycin-resistance cassette inserted downstream of the targeted exon. The targeting construct was introduced into embryonic stem (ES) cells by electroporation at the Siteman Cancer Center ES Cell Core at Washington University in St. Louis, Missouri. Positive ES cell clones were injected into C57BL/6J blastocysts by the Mouse Genetics Core at Washington University School of Medicine. Resulting chimeric mice were bred with C57BL/6J mice, and germline transmission of the targeted allele was confirmed. The mice were subsequently crossed with Flp-expressing mice to excise the neomycin-resistance cassette and backcrossed to a C57BL/6N background. The *Ppara^fl/fl^* mice were bred with C57BL/6N mice expressing MerCreMer recombinase under control of the αMHC promoter (JAX stock #005657).^66^ Tamoxifen prepared in corn oil was administered to adult mice at 50 mg/kg by intraperitoneal injection every 24 hours for two total injections for cardiomyocyte-specific *Ppara*-deficient mice. Endpoints were acquired 10-14 days post final tamoxifen injection unless otherwise specified and compared to littermate Cre negative controls.

### RNA Isolation and Quantitative RT-PCR

Total RNA was isolated from frozen homogenized cardiac or cells using 700 µl Qiazol. Following homogenization, a chloroform extraction was performed and samples were centrifuged at 12,000 rcf for 15 minutes. The upper aqueous layer was transferred to 1.5 volumes of 70% ethanol, mixing by inversion. Total RNA purification was performed using the RNeasy Mini Kit (Qiagen) following manufacturer’s instructions. cDNA was synthesized using AffinityScript qPCR cDNA Synthesis Kit (Agilent) using 0.25 µg total RNA, following manufacturer’s instructions. PCR reactions were prepared using Brilliant II SYBR Master Mix (Agilent)on a QuantStudio 6 Flex Real-Time PCR System (Applied Biosystems) with specific primers for each gene in triplicate according to manufacturer’s instructions. The expression of target mRNAs was normalized by that of *Rplp0* (36B4). The following thermal cycler conditions were used: preincubation at 95 °C for 3 min, amplification at 95 °C for 10 s, and at 60 °C for 20 s. ΔΔCt method was used for calculating the gene expression levels.

### RNA-seq Library Preparation, Sequencing, and Analysis

RNA library preparation and sequencing were performed by AZENTA. RNA-seq libraries were prepared using the NEBNext Ultra RNA Library Prep Kit for Illumina (New England BioLabs). Library concentrations were quantified using a Qubit 2.0 Fluorometer (Life Technologies), and library quality was assessed using an Agilent TapeStation (Agilent Technologies). Libraries were clustered on a single flow-cell lane and sequenced on an Illumina HiSeq 4000 or equivalent platform according to the manufacturer’s instructions, using a 150-bp paired-end sequencing configuration. Image analysis and base calling were performed using HiSeq Control Software. Raw sequencing data were converted to FASTQ files and demultiplexed using Illumina bcl2fastq software (v2.17). Reads were quantified using Salmon (v1.10.2)^67^ using mouse reference genome GRCm38. Transcript-level abundance estimates were summarized to gene-level counts using the tximport package in R. Differential gene expression analysis was performed using DESeq2 (v1.44.0).^68^ Genes with an adjusted *P* value (false discovery rate [FDR]) ≤ 0.05 and an absolute fold change ≥ 1.2 were considered differentially expressed genes (DEGs). GO term enrichment of DEGs, upregulated and downregulated separately, was tested using g:Profler web service^69^; GO and KEGG terms with adjusted p value < 0.05 and at least 2-fold enrichment vs. whole genome background, were selected.

### Immunoblot Analysis

Total protein from cells or frozen homogenized heart tissue was extracted using ice-cold RIPA buffer supplemented with 100X protease/phosphatase inhibitor cocktail (Thermo Scientific). Lysates were sonicated on ice before centrifugation at 16,000 x *g* for 20 minutes at 4°C. The resulting supernatants were collected, and protein concentrations were determined using the Micro BCA Protein Assay Kit (Thermo Scientific). Equal amounts of protein were separated by SDS-PAGE and transferred onto nitrocellulose membranes overnight at 4°C. Following a 1-hour blocking step at room temperature with Odyssey Blocking Buffer (LI-COR Biosciences), membranes were incubated overnight at 4°C with primary antibody diluted in Odyssey Blocking Buffer supplemented with 0.2% Tween. After three 5-minute washes in TBS-T at room temperature, membranes were incubated for 1 hour at room temperature with IRDye secondary antibodies (LI-COR Biosciences), diluted in Odyssey Blocking Buffer supplemented with 0.2% Tween. Following four 5-minute washes in TBS-T at room temperature, fluorescent signal was acquired using the LI-COR Odyssey imaging system, and protein band intensities were measured with Image Studio software (LI-COR Biosciences).

### Adult Mouse Cardiomyocyte Isolation

Adult mouse ventricular cardiomyocytes were isolated using a modified Langendorff-free method as previously described.^70^ Briefly, mice were anesthetized with intraperitoneal pentobarbital, and hearts were rapidly excised following thoracotomy. EDTA and perfusion buffers were injected sequentially into the ventricles, followed by enzymatic digestion using collagenase type 2 (0.5 mg/mL), collagenase type 4 (0.5 mg/mL), and protease XIV (0.05 mg/mL). Ventricular tissue was then minced and gently triturated to dissociate cardiomyocytes. Digestion was terminated using stop buffer containing 5% fetal bovine serum (FBS), and the cell suspension was filtered through a 100-μm cell strainer. Cardiomyocytes were allowed to sediment by gravity and subjected to three perfusion buffer washes.

For immunofluorescence and contractility studies, cardiomyocyte pellets were instead subjected to sequential calcium reintroduction using perfusion buffer containing increasing proportions of SAB/HBSS-based culture medium (1X insulin-transferrin-selenium, 0.1% BSA). SAB/HBSS: 114 mM NaCl, 4.5 mM KCl, 1.2 mM KH_2_PO_4_, 1.16 mM MgSO_4_, 20 mM HEPES, 1.8 mM CaCl_2_, 25.5 mM NaHCO_3_) pH 7.2. For immunofluorescence, cells were plated on laminin-coated chamber slides in SAB/HBSS-based plating medium supplemented with 5% FBS and 1% 2,3-butanedione monoxime (BDM). For contractility studies, cells were resuspended in SAB/HBSS-based culture medium containing 1 g/L glucose, plated on glass bottom dishes and allowed to equilibrate at 37 °C 5% CO_2_ for at least 20 minutes prior to stimulation.

### Neonatal Rat Ventricular Myocyte Isolation and Culture

Neonatal rat ventricular myocytes (NRVMs) were isolated from 1-day-old rat pups using the Neonatal Cardiomyocyte Isolation System (Worthington Biochemical Corporation), according to the manufacturer’s instructions. Briefly, hearts were excised, rinsed in ice-cold calcium- and magnesium-free Hank’s balanced salt solution (HBSS), and minced into small pieces. The minced tissue was incubated overnight at 4°C in HBSS containing 50 μg/mL trypsin. The following day, soybean trypsin inhibitor was added to inhibit trypsin activity, followed by enzymatic digestion with collagenase. The tissue was gently triturated to dissociate the cells, and the resulting cell suspension was filtered to remove undigested tissue. Cells were collected by centrifugation and resuspended in culture medium (Ham’s F-10 medium supplemented with 10% horse serum, 5% fetal bovine serum, and 1× penicillin-streptomycin). To reduce fibroblast contamination, the cell suspension was pre-plated on Primaria (Corning) culture plates for 1–2 h. The nonadherent cell fraction, enriched for cardiomyocytes, was collected and plated on fibronectin-coated culture plates (10 μg/mL). Cells were maintained at 37°C in a humidified incubator containing 5% CO₂. Knockdown studies were performed 48 hours following initial plating by siRNA transfection using Lipofectamine RNAiMAX (Invitrogen) according to manufacturer instructions and endpoints were acquired 72 hours following transfection.

### Mitochondrial isolation

Food was removed 2 h before experiments and mice were anesthetized with sodium pentobarbital (150 mg/kg body weight). When areflexic, hearts were excised and immediately placed in ice-cold PBS containing 10 mM EDTA (pH 7.4). Mitochondria were isolated by differential centrifugation with modifications^71^ using the following buffers: Buffer A – 100 mM KCl, 50 mM MOPS, 1 mM EGTA, 5 mM MgSO_4_ (pH 7.1); and Buffer B – Buffer A supplemented with 2 g/L fatty acid–free bovine serum albumin (BSA). Tissues were minced with surgical scissors in 1.5 mL Buffer A, transferred to a 50 mL conical tube, and incubated in 10 mL Buffer A containing 0.05% trypsin on ice for 5 min with gentle vortexing every 30 s. The minced suspensions were centrifuged at 200 × *g* for 5 min at 4°C, and the supernatant was discarded. The tissue pellet was resuspended in 6 mL Buffer B, homogenized with an ice-chilled Teflon pestle in a borosilicate glass vessel, and centrifuged at 800 × *g* for 5 min at 4 °C. The supernatant containing mitochondria was filtered through two layers of surgical gauze and centrifuged at 9,000 × *g* for 10 min at 4 °C. Mitochondrial pellets were resuspended in 1.2 mL Buffer B with an ice-chilled Teflon pestle and centrifuged at 9,000 × *g* for 3 min at 4 °C. Pellets were then resuspended in 1 mL Buffer A to remove BSA and centrifuged at 9,000 × *g* for 3 min at 4 °C. Buffer A was aspirated, and the final mitochondrial pellets were resuspended in 75 μL Buffer A. Protein concentration was determined with the Pierce BCA protein assay, and mitochondria were adjusted to a final concentration of 10 mg/mL for all functional assays.

### Mitochondrial Respiratory Control

High-resolution respirometry was performed with an Oroboros Oxygraph-2k (O2K) using a modified version of the creatine kinase (CK) bioenergetic clamp^72,73^ in the presence of excess CK and known amounts of ATP, creatine (Cr), and phosphocreatine (PCr), as described previously.^74^ Assays were conducted in 2 mL Buffer Z (105 mM MES potassium salt, 30 mM KCl, 10 mM KH_2_PO_4_, 5 mM MgCl_2_) supplemented with Cr (5 mM), PCr (1.5 mM), CK (20 U/mL), fatty acid–free BSA (2.5 mg/mL), KHCO_3_ (2 mM), and EGTA (1 mM; pH 7.2) at 37 °C with constant stirring. At the start of each assay, isolated mitochondria (0.02 mg/mL; 40 μg) were added to the assay buffer, followed by respiratory substrates and then ATP (5 mM). PCr was added sequentially to final concentrations of 3, 6, 9, 12, and 15 mM, producing stepwise changes in the free energy of ATP hydrolysis (ΔG_ATP_). Substrate combinations for each study are described in the figure legends. All substrates were provided at concentrations that are saturating for *J*O_2_. Substrate were as follows: Pyruvate (5 mM), Malate (2.5 mM), Palmitoyl-L-Carnitine (20 µM), Octanol-L-Carnitine (0.2 mM), L-Carnitine (2 mM), Succinate (10 mM), Rotenone (5 µM).

### Mitochondrial Membrane Potential

Mitochondrial membrane potential (ΔΨ_m_) were measured by fluorescence, in parallel with the *J*O_2_ assays, using a PTI QuantaMaster Spectrofluorometer with a Quantum Northwest 4-cuvette revolving turret and magnetic stir bars to permit continuous and uniform mixing. Cuvettes were Spectrosil Quartz with a 5 mm path length and were kept open to air during the assays (Starna; 23-5.45-Q-5). ΔΨ_m_ was determined with the ratiometric fluorescent dye tetramethylrhodamine methyl ester (TMRM) at excitation/emission (λex/λem) wavelengths of 572/590 nm and 551/590 nm. NAD(P)H autofluorescence was recorded at λex/λem 340/450 nm. All assays were conducted in 0.2 mL Buffer Z supplemented with Cr (5 mM), PCr (1.5 mM), CK (20 U/mL), fatty acid–free BSA (2.5 mg/mL), KHCO_3_ (2 mM), EGTA (1 mM; pH 7.2), and TMRM (0.2 µM) at 37 °C with constant stirring. Mitochondria (0.1 mg/mL; 20 μg) were added to the assay buffer, followed by respiratory substrates, ATP (5 mM), and sequential additions of PCr to final concentrations of 3, 6, 9, 12, and 15 mM. ΔΨ_m_ can be approximated by applying the Nernst equation to the buffer K^+^ concentrations produced by sequential KCl additions. ^75^

### Electron Microscopy

For transmission electron microscopy, tissue and cell samples were immersion-fixed overnight at 4°C in a solution containing 2.5% glutaraldehyde and 2.0% paraformaldehyde prepared in 0.1 mol/L sodium cacodylate buffer (pH 7.4). Following buffer rinses, samples were post-fixed in 2.0% osmium tetroxide supplemented with 1.5% potassium ferricyanide (K₃Fe(CN)₆) for 1 hour at room temperature and washed with distilled water. Specimens were then stained en bloc with 2% uranyl acetate, dehydrated through a graded ethanol series, and embedded in EMbed-812 resin (Electron Microscopy Sciences). Ultrathin sections were subsequently stained with uranyl acetate and lead citrate and imaged using Thermo-Fisher Talos L120C G2 Transmission Electron Microscope.

### Immunofluorescence

Adult cardiomyocytes plated on chamber slides were gently washed twice with phosphate-buffered saline (PBS) and fixed with 37 °C 4% paraformaldehyde (PFA) containing 0.001% Triton X-100 for 10 minutes. Samples were washed three times with warm PBS for 5 minutes per wash, permeabilized with 0.1% Triton X-100 in PBS for 10 minutes, and blocked with 4% bovine serum albumin (BSA) in PBS for 20 minutes at room temperature. Neonatal isolated cardiomyocytes cultured on coverslips were incubated with 10 μM 5-ethynyl-2′-deoxyuridine (EdU) for 8 h prior to fixation to assess DNA synthesis where applicable. Cells were gently washed twice with 1 mL ice-cold phosphate-buffered saline (PBS) and fixed with 4% paraformaldehyde (PFA) for 30 min on ice. Following fixation, cells were washed three times with 1 mL ice-cold PBS for 5 min per wash. Incorporated EdU was detected using the Click-iT™ EdU imaging assay (Thermo Fisher Scientific) according to the manufacturer’s instructions prior to immunofluorescence staining.

For immunofluorescence, cells were blocked and permeabilized using a solution containing 1% bovine serum albumin (BSA), 0.1% Triton X-100, and 50 mM glycine in PBS for 20 min at room temperature. Primary antibodies were diluted in 1% BSA in PBS and applied directly to the coverslips. Samples were incubated overnight at 4°C. The following day, coverslips were washed three times with PBS for 5 min per wash and incubated with Alexa Fluor-conjugated secondary antibodies diluted 1:500 in 1% BSA in PBS for 2 h at room temperature in the dark. Samples were subsequently washed three times with PBS for 5 min per wash. For nuclear counterstaining, 4′,6-diamidino-2-phenylindole (DAPI) was diluted in PBS to a final concentration of 300 nM and applied to each well (500 μL per well) for 1–5 min. Samples were washed twice with PBS for 5 min per wash. Coverslips were mounted onto microscope slides using ProLong Diamond Antifade Mountant (Invitrogen).

### Histology

For S-phase tracing, 100 mg/kg 5-ethynyl-2′-deoxyuridine (EdU) was administered by intraperitoneal injection as described. Hearts were excised and washed with cold PBS prior to fixing overnight at 4°C in 4% PFA. The next day, hearts were washed with cold PBS and dehydrated with increasing concentration of ethanol. Paraffin-embedded tissue was sectioned at 6 µm using a microtome and mounted onto glass slides. Sections were deparaffinized in xylene and rehydrated through a graded ethanol series (100% and 95% ethanol), followed by distilled water.

For immunohistochemistry, endogenous peroxidase activity was quenched using 3% hydrogen peroxide in distilled water. Sections were washed in 0.1% PBST and blocked with 10% normal serum in 0.5% PBST for 30–60 min at room temperature. Incorporated EdU was detected using the Click-iT™ EdU imaging assay (Thermo Fisher Scientific) according to the manufacturer’s instructions prior to immunofluorescence staining. Sections were incubated with primary antibodies diluted in 0.1% PBST overnight at 4°C. Following washes in 0.1% PBST, sections were incubated with ImmPRESS peroxidase-conjugated secondary antibody (Vector Laboratories, MP-7401) for 30–60 min at room temperature. Fluorescence signal was amplified using a tyramide signal amplification (TSA) fluorescence system (PerkinElmer, NEL701A001KT), prepared at a 1:50 dilution in amplification diluent and applied for 4 min at room temperature. Sections were washed in 0.1% PBST, stained with DAPI and mounted using VECTASHIELD mounting medium (Vector Laboratories).

For Picosirius Red/Fast Green staining deparaffinized sections were incubated in Picrosirius Red staining solution containing 0.1% Direct Red (MilliporeSigma) and 0.1% Fast Green (MilliporeSigma) in picric acid for 1 h. Sections were subsequently washed in 0.5% acetic acid, rinsed with distilled water, dehydrated through a graded ethanol series, cleared in xylene, and mounted for imaging.

### Microscopy Imaging

Widefield fluorescence images were acquired using a Zeiss Axio Observer 7 inverted microscope equipped with a 20× objective and a Colibri 7 LED illumination system. Images were captured using a Zeiss Axiocam 702 monochrome CMOS camera. Fluorescence excitation and emission were controlled using the microscope’s LED illumination system and motorized emission filter wheel. Image acquisition was performed using ZEN Blue software (Zeiss).

Confocal fluorescence images were acquired using an Olympus IX71 inverted microscope equipped with a Visitech VT-iSIM scan head for enhanced spatial resolution in the x, y, and z dimensions. Images were captured using a Hamamatsu ORCA-Quest qCMOS camera. Fluorescence excitation was provided by 405, 488, and 561 nm laser lines. Image acquisition was performed using VisiView software (Visitron Systems).

### Quantification of Total Cardiomyocytes

Hearts were dissected, the atria were removed, and the remaining tissue was rinsed in ice-cold PBS containing 25 mM KCl. Hearts were minced into pieces smaller than 1 mm and fixed in 1% paraformaldehyde (PFA) for 1 h 40 min at room temperature with gentle shaking. Tissue fragments were washed three times with PBS and incubated in 1 mL digestion buffer (PBS containing 0.5 U/mL collagenase B and 0.2% sodium azide) at 37°C with rotation at 60 rpm overnight. The following day, released cardiomyocytes were collected from the supernatant and stored at 4°C, while the remaining tissue was subjected to repeated overnight digestion in fresh digestion buffer until fully digested. Collected cardiomyocytes were combined and washed by adding 1 mL PBS and allowing them to settle for 24 h at 4°C. The supernatant was subsequently removed, and cells were resuspended in 1 mL PBS and allowed to settle for an additional 24 h at 4°C. After a second wash and settling period, cells were resuspended in 1 mL PBS. Cell concentration was determined by diluting the suspension and loading into a Sedgewick–Rafter counting chamber, and counting cells across 20–30 squares by microscopy.

### Echocardiography

Left ventricular function was assessed independently at both study sites using a Fujifilm VisualSonics ultrasound system. At the Rodent Cardiovascular Phenotyping Core of the University of Pennsylvania Cardiovascular Institute, adult mice were anesthetized by intraperitoneal administration of 2% avertin (0.05 mg/g body weight), with the dose adjusted to maintain a heart rate near or above 600 beats/min for assessment of left ventricular systolic function. Hair was removed from the anterior chest using a chemical depilatory, and mice were positioned in the left lateral decubitus position on a warming pad to maintain body temperature. Ultrasound gel was applied to the chest, and care was taken to ensure adequate transducer contact while minimizing pressure on the thorax. Two-dimensional long-axis and short-axis images and M-mode recordings were acquired. Myocardial strain was assessed using speckle-tracking echocardiography. Two-dimensional echocardiographic images were analyzed to quantify left ventricular myocardial strain and strain rate. Global longitudinal strain (GLS), global radial strain, and global circumferential strain were assessed where available. Peak systolic strain rate and diastolic strain rates were used to characterize myocardial contraction and relaxation, respectively. Strain and strain-rate measurements were obtained using the manufacturer’s image-analysis software (VevoStrain). In the myocardial infarction model, LV regional wall motion was assessed from the base to the apex. Five two-dimensional short-axis cine loops were acquired at equal intervals between the base and apex of the LV. Each cross-section was subdivided into 12 radial segments (60 segments in total). Wall motion within each segment was visually assessed and scored as normal (1), hypokinetic (2), or akinetic (3). A segmental wall motion score index (SWMSI) was calculated as the ratio of the sum of wall motion scores across all segments. Echocardiography acquisition and analysis was performed by investigators blinded to treatment groups.

### Myocardial Infarction

The myocardial infarction (MI) surgeries were performed on 8-week-old male C57BL6/J mice. The mice were anesthetized with ketamine (100mg/kg)/xylazine (10mg/kg) and then intubated and ventilated (Harvard Apparatus). The left anterior descending branch (LAD) of the left coronary artery was permanently ligated with an 8-0 nylon suture following intercostal thoracotomy. Sham-operated MI animals underwent the identical procedure without the LAD ligation.

### Closed-Chest Ischemia Reperfusion

The closed-chest model of I/R has been described previously.^76^ Briefly, an initial instrumental surgery was performed on 2-3-month-old C57/B6 mice. The mice were anesthetized with ketamine (100mg/kg)/xylazine (10mg/kg) and then intubated and ventilated (Harvard Apparatus). Following a midline incision, an 8-0 nylon suture was then placed around the proximal LAD. The suture was then threaded through a 1 mm piece of polyethylene tubing, served as an occlude, forming a loose snare. Each end of the suture through the thorax was embedded in a subcutaneous pocket. The surgical mice were allowed to recover for 2 weeks before induction of ischemia. The mice were then anesthetized with 2.5% isoflurane. A parasternal long-axis baseline echocardiogram was then performed to ensure that LAD ligation did not occur prior to the ischemic procedure. The skin and the 8-0 suture embedded in subcutaneous pocket were exposed, the ischemia was induced by pulling the end of 8-0 suture. The sufficient ischemic event was confirmed by ST-segment elevation on the ECG and visualization of wall motion abnormality using echocardiography (long and short-axis). Following 60 minutes of ischemia time, the pulling tension was released, and the 8-0 suture end were replaced in the subcutaneous pocket, and the skin was then closed. Sham-operated animals underwent the identical procedure without pulling the end of suture.

### Cardiomyocyte Contractility

Cardiomyocytes were field-stimulated at 1 Hz using a MyoPacer (IonOptix, MYP100) with custom-fabricated carbon electrodes positioned in the bath medium. Sarcomere length was recorded by high-speed video microscopy using a Nikon PU-2000 inverted microscope equipped with a 40X objective. After 10–15 s of pacing to allow contractions to reach a steady state, sarcomere length changes were analyzed by Fourier transform using IonWizard software (IonOptix). At least ten consecutive steady-state contractions were recorded and analyzed per cardiomyocyte to obtain representative measurements of contractile function. All measurements were performed in a closed chamber maintained at 37°C.

### Arterial Plasma Sampling and Infusion Experiments

Aseptic surgery was performed to implant two catheters-one in the right jugular vein and one in the left carotid artery. The catheters connected to a two-channel vascular access button under the skin on the back of the mouse. The mice were anesthetized using isoflurane prior to surgery and given at least 7 days to recover prior to any experimentation. On the day of the infusion experiment, mice were transferred to new cages at 0800 hr with access to food and water. Mice were infused for 2 hours starting at 1300. For each arterial blood draw, 30 μL of waste blood was drawn up using a Hamilton syringe before ∼20-30 μL of arterial blood was collected into heparinized blood collection tubes. The 30 μL of waste blood was then re-injected into the arterial line. A total of 4 blood draws were completed per mouse. Blood samples were stored on ice and centrifuged at 4 °C and 10,000 x g for 15 minutes to obtain plasma samples. Tissue harvest was performed at the end of the infusion after euthanasia with pentobarbital followed by cervical dislocation. Tissues were rapidly frozen using a liquid nitrogen cooled Wollenberger clamp and stored at -80°C. Water-soluble [U-^13^C]-labeled glucose (D-GLUCOSE, U-13C6, 99%, Cambridge Isotope Laboratories, Cat# CLM-1396-5) was prepared in sterile normal saline at a concentration of 300mM at an infusion rate of 0.1uL/min/g body weight.

For plasma metabolite extraction, plasma (5 μL) was added to 100 μL of -20 °C 40:40:20 acetonitrile:methanol:water (extraction solvent), vortexed and incubated on ice for at least 10 min. This mixture was centrifuged at 16,000 x g for 10 min. at 4 °C. The supernatant was transferred to a new tube. Next, 50 μL of extraction solvent was added to the pellet, followed by vortexing and centrifuging at 16,000 x g for 10 min. at 4 °C. The second supernatant was then combined with the first supernatant.

For tissue metabolite extraction, frozen tissue samples stored at -80 °C were ground at liquid nitrogen temperature with a Cryomill (Retsch, Newtown, PA). The tissue powder was then weighed (∼20mg) and mixed with -20 °C 40:40:20 acetonitrile:methanol:water. The volume of extraction solution (μL) was 40x the tissue weight (mg) to make a concentration of 25 mg/mL. Samples were vortexed and then centrifuged twice at 16,000 x g for 10 min. at 4 °C. The final supernatant was transferred to LC-MS tubes for analysis.

### Neonatal Rat Ventricular Myocyte ^13^C-Glucose Tracing

Neonatal rat ventricular myocytes (NRVMs) were cultured for 72 h following siRNA-mediated knockdown prior to stable isotope tracing. Culture medium was replaced with glucose-free F10 medium supplemented with 5% dialyzed fetal bovine serum (FBS) and 5.13 mM [1,2-¹³C₂]-glucose. Cells were incubated in labeling medium for 2 h, washed with warm 0.9% NaCl saline, and quenched with 75 µL of ice-cold 80% methanol per well. Cells were scraped from the culture plates, and the resulting extracts were centrifuged at 16,000 × g for 10 min at 4°C. The supernatants were collected for subsequent metabolite analysis by liquid chromatography–mass spectrometry (LC-MS).

### LC-MS Quantification of Metabolites for Stable Isotope Labeling

A quadrupole-orbitrap mass spectrometer (Q Exactive, Thermo Fisher Scientific, San Jose, CA) operating in negative mode was coupled to hydrophobic interaction chromatography (HILIC) via electrospray ionization. Scans were performed from m/z 60 to 1000 for in vivo studies and from m/z 150-400 for NRVM isotope tracing at 1 Hz and 140,000 resolution. LC separation was on a XBridge Premier BEH Amide VanGaurd FIT Column (2.5 Aum, 2.1 mm x 150 mm; Waters, Milford, MA) using a gradient of solvent A (20 mM ammonium acetate, 20 mM ammonium hydroxide in 95:5 water:acetonitrile, pH 9.5) and solvent B (acetonitrile). Flow rate was 150 μL/min. The LC gradient was: 0 min, 85% B; 2 min, 85% B; 3 min, 80% B; 5 min, 80% B; 6 min, 75% B; 7 min 75% B; 8 min, 70% B; 9 min, 70% B; 10 min, 50% B; 12 min, 50% B; 13 min, 25% B; 16 min 25% B; 18 min, 0% B; 23 min, 0% B; 24 min, 85% B. Autosampler temperature was 4 °C and injection volume was 10 μL.

Metabolites were confirmed by exact mass and retention time match to authenticated standards. Data was analyzed using El-MAVEN (Elucidata) software. Isotope labeling was corrected for natural ^13^C abundance and isotopologue fractional distribution was calculated using AccuCor (https://github.com/XiaoyangSu/AccuCor). Total fractional labeling was calculated as the sum of all labeled isotopologues. Relative abundance was calculated as the sum of isotopologue signal intensity for a particular metabolite normalized to median signal intensity across all detected metabolites.

Circulatory flux calculations for in vivo studies were performed as previously described in detail^77^. Briefly, we infused uniformly ^13^C-labeled form of glucose and at pseudo-steady-state we measured the mass isotope distribution of glucose in plasma. The circulatory flux F_circ_ is defined as:

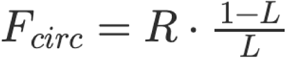

where R is the infusion rate and L is the fraction of labeled carbon atoms in glucose. L is calculated as:

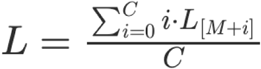

where L_[M+i]_ is the fraction of the labeled form of the nutrient in plasma and there are a total of number of C+1 labeled forms for glucose.

### LC/MS/MS Quantitation of Amino Acids, Organic Acids, Gly/PPP Intermediates

Mouse hearts were homogenized in 500 µL of 50% acidified acetonitrile (0.3% formic acid) for extraction of amino acids and organic acids and in 250 µL of 80% methanol for gly/PPP intermediates according to validated, optimized protocols as previous described.^78^ Separate aliquots of homogenates for each metabolite class were further extracted with methanol, vortexed, centrifuged at 18,000 x g at 4 °C, and the methanol supernatant was dried under nitrogen at 45 °C. Amino acids were derivatized with a Waters AccQ-Tag ultra derivatization kit, organic acids were derivatized with ortho-benzylhydroxylamine, and gly/PPP intermediates were reconstituted in HPLC mobile phases without derivatization. Each metabolite class was quantitated with a separate LC/MS/MS method using multiple reaction monitoring with calibration standards and isotopically-labelled internal standards on an Agilent 1290 Infinity UHPLC/6495 triple quadrupole mass spectrometer. Raw data was processed using Mass Hunter quantitative analysis software (Agilent). Calibration curves (R^2^ = 0.99 or greater) were either fitted with a linear or a quadratic curve with a 1/X or 1/X^2^ weighting.

### Media Lactate Measurement

Lactate levels in conditioned culture medium were measured 72 h after siRNA-mediated knockdown using the Lactate-Glo™ Assay (Promega), according to the manufacturer’s instructions. Briefly, culture medium was collected and mixed with an equal volume of Lactate Detection Reagent in a 96-well plate. Samples were incubated for 60 min at room temperature, and luminescence was measured using a plate reader.

### 2DG Uptake Assay

Glucose uptake was measured 72 h after siRNA-mediated knockdown using the 2-Deoxyglucose (2DG) Glucose Uptake-Glo™ Assay (Promega), according to the manufacturer’s instructions. Cells were seeded in 96-well plates and preincubated in glucose-free F10 medium for 1 h at 37°C. The medium was then removed, and cells were incubated with 50 µL of 1 mM 2-deoxyglucose in phosphate-buffered saline (PBS) for 10 min at room temperature. Stop Buffer (25 µL) and Neutralization Buffer (25 µL) were added sequentially to each well, followed by 100 µL of 2DG6P detection reagent. The detection reagent was prepared according to the assay protocol and added to wells. Following a 1 h incubation at room temperature, luminescence was measured. Luminescence was normalized to cell viability, quantified by Cell Titer Glo 2.0 (Promega) assay in a duplicate plate according to the manufacturer’s instructions.

### Reverse-Phase Protein Array

Protein samples were submitted to the Functional Proteomics Reverse Phase Protein Array Core Facility at The University of Texas MD Anderson Cancer Center for analysis. Protein lysates were arrayed onto nitrocellulose-coated slides and probed with antibodies against proteins of interest. Signal intensities were quantified and normalized by the facility. Level 4 data, incorporating protein-loading normalization and additional normalization across samples, were used for downstream analysis. Following Student’s t-test, proteins with a *p* value ≤ 0.05 and an absolute fold change ≥ 1.1 were considered differentially expressed proteins.

### Nuclear Isolation

Heart tissue was powderized under liquid nitrogen and transferred to a prechilled Dounce homogenizer containing 1.5 mL of NP-40 nuclear isolation buffer per heart (10 mM Tris-HCl, 10 mM NaCl, 3 mM MgCl₂, and 0.1% NP-40) supplemented with 1× Halt Protease and Phosphatase Inhibitor Cocktail (EDTA-free; Thermo Fisher Scientific). Samples were incubated on ice for 8 min and homogenized using a loose-fitting pestle for 15 strokes followed by a tight-fitting pestle for 25 strokes. Nuclear isolation was assessed by Trypan Blue staining. Homogenates were sequentially filtered through 70-µm and 40-µm cell strainers and centrifuged at 500 × g for 5 min at 4°C. The supernatant was collected as the cytoplasmic fraction. The nuclear pellet was resuspended in 100 µL of RIPA nuclear lysis buffer (50 mM Tris-HCl, pH 7.4, 150 mM NaCl, 0.1% NP-40, 0.1% SDS, and 0.5% sodium deoxycholate) supplemented with 1× protease and phosphatase inhibitor cocktail and incubated on ice for 10 min. Samples were centrifuged at maximum speed for 10 min, and the resulting supernatant was collected as the nuclear fraction.

### Quantification of Cardiomyocyte Morphology

Cardiomyocyte morphology was quantified using Qupath.^79^ Individual cardiomyocytes from imaged histological sections were manually outlined based on wheat germ agglutinin (WGA) staining to define regions of interest (ROIs). Area and solidity were measured in Qupath. Solidity was calculated as the cell area divided by the area of its convex hull, with values closer to 1 indicating a less concave shape.

### Quantification of Sarcomere Organization and Density

Sarcomere organization and density were quantified using Fiji (ImageJ)^80^ in images of F-actin-stained isolated cardiomyocytes. Z-stack images were deconvolved prior to quantification. Actin disorganization was assessed using the Directionality plugin with the Fourier components method, with angular dispersion reported in degrees; greater dispersion indicated increased actin disorganization. Sarcomere density was assessed by measuring the mean fluorescence intensity of F-actin staining across the area of each cardiomyocyte. At least 20 cardiomyocytes per heart were analyzed for each measurement.

### Quantification of Scar Size

Myocardial scar size was assessed in Picrosirius Red/Fast Green-stained and imaged heart sections using Aperio ImageScope software (Leica). Five representative sections from the apical, midventricular, and basal regions of each heart were analyzed using midline analysis. Scar size was quantified as the percentage of the left ventricular myocardial midline circumference occupied by scar tissue, calculated as the sum of scar lengths divided by the sum of the total left ventricular myocardial midline circumferences across analyzed sections.

### Quantification of Neonatal Rat Ventricular Myocyte Cell Cycle Markers

Cell cycle marker expression in stained and imaged neonatal rat ventricular myocytes (NRVMs) was quantified using QuPath^79^. Nuclei were identified based on DAPI staining, and a Random Trees classifier was trained using control images to identify cardiomyocytes and classify cardiomyocytes as positive for the respective cell cycle markers. The trained classifier was applied to experimental images to quantify total cardiomyocytes and marker-positive cardiomyocytes. Cell cycle marker positivity was expressed as the proportion of cardiomyocytes positive for each marker relative to the total number of cardiomyocytes analyzed.

## ACKNOWLEDGEMENTS

The cardiac surgeries and echocardiography were performed by the Rodent Cardiovascular Phenotyping Core (RRID: SCR_022419) at the University of Pennsylvania supported by the Penn Cardiovascular Institute and NIH S10OD016393. We thank the CBD microscopy score for use of their equipment (RRID:SCR_022373). Metabolomics studies were performed by the Penn Metabolomics Core (RRID:SCR_022381) supported by the Penn Cardiovascular Institute and, in part, by NCI P30 CA016520 and NIH P30DK050306. This work was supported by NIH R35 HL177035 (D.P.K.). Approximately $750,000 (100 percent) of this project was financed with federal funds.

## AUTHOR CONTRIBUTION

SMH conceived of the study, performed experiments, analyzed data and wrote the manuscript. DPK conceived of the study, supervised the work, wrote and edited the manuscript. MW, TRK, JA, TS, JJ performed experiments and analyzed data, TCL generated mouse line and edited the manuscript, KB analyzed data, LL performed histology preparations and GZ, ZA, DMM edited the manuscript.

## Reference

1. Sakamoto, T., and Kelly, D.P. (2024). Cardiac maturation. J Mol Cell Cardiol 187, 38–50. 10.1016/j.yjmcc.2023.12.008.

2. Hashimoto, H., Olson, E.N., and Bassel-Duby, R. (2018). Therapeutic approaches for cardiac regeneration and repair. Nat Rev Cardiol 15, 585–600. 10.1038/s41569-018-0036-6.

3. Mohamed, T.M.A., Abouleisa, R., and Hill, B.G. (2022). Metabolic Determinants of Cardiomyocyte Proliferation. Stem Cells 40, 458–467. 10.1093/stmcls/sxac016.

4. Deberardinis, R.J., Sayed, N., Ditsworth, D., and Thompson, C.B. (2008). Brick by brick: metabolism and tumor cell growth. Curr Opin Genet Dev 18, 54–61. 10.1016/j.gde.2008.02.003.

5. Lopaschuk, G.D., Ussher, J.R., Folmes, C.D., Jaswal, J.S., and Stanley, W.C. (2010). Myocardial fatty acid metabolism in health and disease. Physiol Rev 90, 207–258. 10.1152/physrev.00015.2009.

6. Puente, B.N., Kimura, W., Muralidhar, S.A., Moon, J., Amatruda, J.F., Phelps, K.L., Grinsfelder, D., Rothermel, B.A., Chen, R., Garcia, J.A., et al. (2014). The oxygen-rich postnatal environment induces cardiomyocyte cell-cycle arrest through DNA damage response. Cell 157, 565–579. 10.1016/j.cell.2014.03.032.

7. Li, X., Wu, F., Gunther, S., Looso, M., Kuenne, C., Zhang, T., Wiesnet, M., Klatt, S., Zukunft, S., Fleming, I., et al. (2023). Inhibition of fatty acid oxidation enables heart regeneration in adult mice. Nature 622, 619–626. 10.1038/s41586-023-06585-5.

8. Magadum, A., Singh, N., Kurian, A.A., Munir, I., Mehmood, T., Brown, K., Sharkar, M.T.K., Chepurko, E., Sassi, Y., Oh, J.G., et al. (2020). Pkm2 Regulates Cardiomyocyte Cell Cycle and Promotes Cardiac Regeneration. Circulation 141, 1249–1265. 10.1161/CIRCULATIONAHA.119.043067.

9. Cardoso, A.C., Lam, N.T., Savla, J.J., Nakada, Y., Pereira, A.H.M., Elnwasany, A., Menendez-Montes, I., Ensley, E.L., Petric, U.B., Sharma, G., et al. (2020). Mitochondrial Substrate Utilization Regulates Cardiomyocyte Cell Cycle Progression. Nat Metab 2, 167–178.

10. Wang, Y.X. (2010). PPARs: diverse regulators in energy metabolism and metabolic diseases. Cell Res 20, 124–137. 10.1038/cr.2010.13.

11. Cheng, L., Ding, G., Qin, Q., Huang, Y., Lewis, W., He, N., Evans, R.M., Schneider, M.D., Brako, F.A., Xiao, Y., et al. (2004). Cardiomyocyte-restricted peroxisome proliferator-activated receptor-delta deletion perturbs myocardial fatty acid oxidation and leads to cardiomyopathy. Nat Med 10, 1245–1250. 10.1038/nm1116.

12. Leone, T.C., Weinheimer, C.J., and Kelly, D.P. (1999). A critical role for the peroxisome proliferator-activated receptor alpha (PPARalpha) in the cellular fasting response: the PPARalpha-null mouse as a model of fatty acid oxidation disorders. Proc Natl Acad Sci U S A 96, 7473–7478. 10.1073/pnas.96.13.7473.

13. Kelly, D.P. (2003). PPARs of the heart: three is a crowd. Circ Res 92, 482–484. 10.1161/01.RES.0000064382.46274.95.

14. Sakamoto, T., Matsuura, T.R., Wan, S., Ryba, D.M., Kim, J.U., Won, K.J., Lai, L., Petucci, C., Petrenko, N., Musunuru, K., et al. (2020). A Critical Role for Estrogen-Related Receptor Signaling in Cardiac Maturation. Circ Res 126, 1685–1702. 10.1161/CIRCRESAHA.119.316100.

15. Li, F., Wang, X., Capasso, J.M., and Gerdes, A.M. (1996). Rapid transition of cardiac myocytes from hyperplasia to hypertrophy during postnatal development. J Mol Cell Cardiol 28, 1737–1746. 10.1006/jmcc.1996.0163.

16. Kim, T.Y., Wang, D., Kim, A.K., Lau, E., Lin, A.J., Liem, D.A., Zhang, J., Zong, N.C., Lam, M.P., and Ping, P. (2012). Metabolic labeling reveals proteome dynamics of mouse mitochondria. Mol Cell Proteomics 11, 1586–1594. 10.1074/mcp.M112.021162.

17. Wang, H., Sreenivasan, U., Hu, H., Saladino, A., Polster, B.M., Lund, L.M., Gong, D.W., Stanley, W.C., and Sztalryd, C. (2011). Perilipin 5, a lipid droplet-associated protein, provides physical and metabolic linkage to mitochondria. J Lipid Res 52, 2159–2168. 10.1194/jlr.M017939.

18. Indiveri, C., Tonazzi, A., and Palmieri, F. (1990). Identification and purification of the carnitine carrier from rat liver mitochondria. Biochim Biophys Acta 1020, 81– 86. 10.1016/0005-2728(90)90096-m.

19. Liang, X., Zhu, D., and Schulz, H. (1999). Delta3,5,7,Delta2,4,6-trienoyl-CoA isomerase, a novel enzyme that functions in the beta-oxidation of polyunsaturated fatty acids with conjugated double bonds. J Biol Chem 274, 13830–13835. 10.1074/jbc.274.20.13830.

20. Izai, K., Uchida, Y., Orii, T., Yamamoto, S., and Hashimoto, T. (1992). Novel fatty acid beta-oxidation enzymes in rat liver mitochondria. I. Purification and properties of very-long-chain acyl-coenzyme A dehydrogenase. J Biol Chem 267, 1027– 1033.

21. Fisher-Wellman, K.H., Davidson, M.T., Narowski, T.M., Lin, C.T., Koves, T.R., and Muoio, D.M. (2018). Mitochondrial Diagnostics: A Multiplexed Assay Platform for Comprehensive Assessment of Mitochondrial Energy Fluxes. Cell Rep 24, 3593– 3606 e3510. 10.1016/j.celrep.2018.08.091.

22. Koves, T.R., Zhang, G.F., Davidson, M.T., Chaves, A.B., Crown, S.B., Johnson, J.M., Slentz, D.H., Grimsrud, P.A., and Muoio, D.M. (2023). Pyruvate-supported flux through medium-chain ketothiolase promotes mitochondrial lipid tolerance in cardiac and skeletal muscles. Cell Metab 35, 1038–1056 e1038. 10.1016/j.cmet.2023.03.016.

23. Muoio, D.M., Noland, R.C., Kovalik, J.P., Seiler, S.E., Davies, M.N., DeBalsi, K.L., Ilkayeva, O.R., Stevens, R.D., Kheterpal, I., Zhang, J., et al. (2012). Muscle-specific deletion of carnitine acetyltransferase compromises glucose tolerance and metabolic flexibility. Cell Metab 15, 764–777. 10.1016/j.cmet.2012.04.005.

24. Bailey, L.R.J., Bugg, D., Reichardt, I.M., Ortac, C.D., Nagle, A., Gunaje, J., Martinson, A., Johnson, R., MacCoss, M.J., Sakamoto, T., et al. (2024). MBNL1 Regulates Programmed Postnatal Switching Between Regenerative and Differentiated Cardiac States. Circulation 149, 1812–1829. 10.1161/CIRCULATIONAHA.123.066860.

25. Ahuja, P., Perriard, E., Perriard, J.C., and Ehler, E. (2004). Sequential myofibrillar breakdown accompanies mitotic division of mammalian cardiomyocytes. J Cell Sci 117, 3295–3306. 10.1242/jcs.01159.

26. Morikawa, Y., Kim, J.H., Li, R.G., Liu, L., Liu, S., Deshmukh, V., Hill, M.C., and Martin, J.F. (2025). YAP Overcomes Mechanical Barriers to Induce Mitotic Rounding and Adult Cardiomyocyte Division. Circulation 151, 76–93. 10.1161/CIRCULATIONAHA.123.066004.

27. Kubin, T., Poling, J., Kostin, S., Gajawada, P., Hein, S., Rees, W., Wietelmann, A., Tanaka, M., Lorchner, H., Schimanski, S., et al. (2011). Oncostatin M is a major mediator of cardiomyocyte dedifferentiation and remodeling. Cell Stem Cell 9, 420–432. 10.1016/j.stem.2011.08.013.

28. Uzbekov, R., Kireyev, I., and Prigent, C. (2002). Centrosome separation: respective role of microtubules and actin filaments. Biol Cell 94, 275–288. 10.1016/s0248-4900(02)01202-9.

29. Minerath, R.A., Kasam, R.K., Swoboda, C.O., Prasad, V., Grimes, K.M., Blair, N.S., Khalil, H., Alfieri, C.M., Eads, L., Saviola, A.J., et al. (2026). Cardiomyocyte-expressed TGFbeta programs early heart maturation and adult myocyte identity. Nat Cardiovasc Res 5, 1159–1178. 10.1038/s44161-026-00892-6.

30. Baniol, M., Murganti, F., Smialowska, A., Panula, J., Lazar, E., Brockman, V., Giatrellis, S., Derks, W., and Bergmann, O. (2021). Identification and characterization of distinct cell cycle stages in cardiomyocytes using the FUCCI transgenic system. Exp Cell Res 408, 112880. 10.1016/j.yexcr.2021.112880.

31. Diehl, J.A. (2002). Cycling to cancer with cyclin D1. Cancer Biol Ther 1, 226–231. 10.4161/cbt.72.

32. Porrello, E.R., Mahmoud, A.I., Simpson, E., Hill, J.A., Richardson, J.A., Olson, E.N., and Sadek, H.A. (2011). Transient regenerative potential of the neonatal mouse heart. Science 331, 1078–1080. 10.1126/science.1200708.

33. Porrello, E.R., Mahmoud, A.I., Simpson, E., Johnson, B.A., Grinsfelder, D., Canseco, D., Mammen, P.P., Rothermel, B.A., Olson, E.N., and Sadek, H.A. (2013). Regulation of neonatal and adult mammalian heart regeneration by the miR-15 family. Proc Natl Acad Sci U S A 110, 187–192. 10.1073/pnas.1208863110.

34. Darehzereshki, A., Rubin, N., Gamba, L., Kim, J., Fraser, J., Huang, Y., Billings, J., Mohammadzadeh, R., Wood, J., Warburton, D., et al. (2015). Differential regenerative capacity of neonatal mouse hearts after cryoinjury. Dev Biol 399, 91–99. 10.1016/j.ydbio.2014.12.018.

35. Hesse, M., Doengi, M., Becker, A., Kimura, K., Voeltz, N., Stein, V., and Fleischmann, B.K. (2018). Midbody Positioning and Distance Between Daughter Nuclei Enable Unequivocal Identification of Cardiomyocyte Cell Division in Mice. Circ Res 123, 1039–1052. 10.1161/CIRCRESAHA.118.312792.

36. Lin, Z., von Gise, A., Zhou, P., Gu, F., Ma, Q., Jiang, J., Yau, A.L., Buck, J.N., Gouin, K.A., van Gorp, P.R., et al. (2014). Cardiac-specific YAP activation improves cardiac function and survival in an experimental murine MI model. Circ Res 115, 354–363. 10.1161/CIRCRESAHA.115.303632.

37. Bersell, K., Arab, S., Haring, B., and Kuhn, B. (2009). Neuregulin1/ErbB4 signaling induces cardiomyocyte proliferation and repair of heart injury. Cell 138, 257–270. 10.1016/j.cell.2009.04.060.

38. Hassink, R.J., Pasumarthi, K.B., Nakajima, H., Rubart, M., Soonpaa, M.H., de la Riviere, A.B., Doevendans, P.A., and Field, L.J. (2008). Cardiomyocyte cell cycle activation improves cardiac function after myocardial infarction. Cardiovasc Res 78, 18–25. 10.1093/cvr/cvm101.

39. Santalucia, T., Boheler, K.R., Brand, N.J., Sahye, U., Fandos, C., Vinals, F., Ferre, J., Testar, X., Palacin, M., and Zorzano, A. (1999). Factors involved in GLUT-1 glucose transporter gene transcription in cardiac muscle. J Biol Chem 274, 17626– 17634. 10.1074/jbc.274.25.17626.

40. Fajardo, V.M., Feng, I., Chen, B.Y., Perez-Ramirez, C.A., Shi, B., Clark, P., Tian, R., Lien, C.L., Pellegrini, M., Christofk, H., et al. (2021). GLUT1 overexpression enhances glucose metabolism and promotes neonatal heart regeneration. Sci Rep 11, 8669. 10.1038/s41598-021-88159-x.

41. Patra, K.C., and Hay, N. (2014). The pentose phosphate pathway and cancer. Trends Biochem Sci 39, 347–354. 10.1016/j.tibs.2014.06.005.

42. Kim, N.H., Cha, Y.H., Lee, J., Lee, S.H., Yang, J.H., Yun, J.S., Cho, E.S., Zhang, X., Nam, M., Kim, N., et al. (2017). Snail reprograms glucose metabolism by repressing phosphofructokinase PFKP allowing cancer cell survival under metabolic stress. Nat Commun 8, 14374. 10.1038/ncomms14374.

43. Nagy, C., and Haschemi, A. (2013). Sedoheptulose kinase regulates cellular carbohydrate metabolism by sedoheptulose 7-phosphate supply. Biochem Soc Trans 41, 674–680. 10.1042/BST20120354.

44. Clasquin, M.F., Melamud, E., Singer, A., Gooding, J.R., Xu, X., Dong, A., Cui, H., Campagna, S.R., Savchenko, A., Yakunin, A.F., et al. (2011). Riboneogenesis in yeast. Cell 145, 969–980. 10.1016/j.cell.2011.05.022.

45. Chen, X., Wu, H., Liu, Y., Liu, L., Houser, S.R., and Wang, W.E. (2024). Metabolic Reprogramming: A Byproduct or a Driver of Cardiomyocyte Proliferation? Circulation 149, 1598–1610. 10.1161/CIRCULATIONAHA.123.065880.

46. Akbani, R., Ng, P.K., Werner, H.M., Shahmoradgoli, M., Zhang, F., Ju, Z., Liu, W., Yang, J.Y., Yoshihara, K., Li, J., et al. (2014). A pan-cancer proteomic perspective on The Cancer Genome Atlas. Nat Commun 5, 3887. 10.1038/ncomms4887.

47. Miyamoto, S., Purcell, N.H., Smith, J.M., Gao, T., Whittaker, R., Huang, K., Castillo, R., Glembotski, C.C., Sussman, M.A., Newton, A.C., and Brown, J.H. (2010). PHLPP-1 negatively regulates Akt activity and survival in the heart. Circ Res 107, 476–484. 10.1161/CIRCRESAHA.109.215020.

48. Sommer, E.M., Dry, H., Cross, D., Guichard, S., Davies, B.R., and Alessi, D.R. (2013). Elevated SGK1 predicts resistance of breast cancer cells to Akt inhibitors. Biochem J 452, 499–508. 10.1042/BJ20130342.

49. Yang, R., Wu, Y., Zou, J., Zhou, J., Wang, M., Hao, X., and Cui, H. (2016). The Hippo transducer TAZ promotes cell proliferation and tumor formation of glioblastoma cells through EGFR pathway. Oncotarget 7, 36255–36265. 10.18632/oncotarget.9199.

50. Chen, X., Li, Y., Luo, J., and Hou, N. (2020). Molecular Mechanism of Hippo-YAP1/TAZ Pathway in Heart Development, Disease, and Regeneration. Front Physiol 11, 389. 10.3389/fphys.2020.00389.

51. Kim, W., Cho, Y.S., Wang, X., Park, O., Ma, X., Kim, H., Gan, W., Jho, E.H., Cha, B., Jeung, Y.J., et al. (2019). Hippo signaling is intrinsically regulated during cell cycle progression by APC/C(Cdh1). Proc Natl Acad Sci U S A 116, 9423–9432. 10.1073/pnas.1821370116.

52. Nishimoto, M., Uranishi, K., Asaka, M.N., Suzuki, A., Mizuno, Y., Hirasaki, M., and Okuda, A. (2019). Transformation of normal cells by aberrant activation of YAP via cMyc with TEAD. Sci Rep 9, 10933. 10.1038/s41598-019-47301-6.

53. Zheng, T.F., Liu, X.L., Li, X., Wang, Q.Q., Zhao, Y.C., Li, X., Li, M.M., Zhang, Y., Zhang, M., Zhang, W.C., et al. (2021). Dickkopf-1 promotes Vascular Smooth Muscle Cell proliferation and migration through upregulating UHRF1 during Cyclic Stretch application. Int J Biol Sci 17, 1234–1249. 10.7150/ijbs.56247.

54. Garbern, J.C., and Lee, R.T. (2022). Heart regeneration: 20 years of progress and renewed optimism. Dev Cell 57, 424–439. 10.1016/j.devcel.2022.01.012.

55. Lopaschuk, G.D., and Stanley, W.C. (1997). Glucose metabolism in the ischemic heart. Circulation 95, 313–315. 10.1161/01.cir.95.2.313.

56. Jain, M., Cui, L., Brenner, D.A., Wang, B., Handy, D.E., Leopold, J.A., Loscalzo, J., Apstein, C.S., and Liao, R. (2004). Increased myocardial dysfunction after ischemia-reperfusion in mice lacking glucose-6-phosphate dehydrogenase. Circulation 109, 898–903. 10.1161/01.CIR.0000112605.43318.CA.

57. Zoccarato, A., Smyrnias, I., Reumiller, C.M., Hafstad, A.D., Chong, M., Richards, D.A., Santos, C.X.C., Visnagri, A., Verma, S., Bromage, D.I., et al. (2025). NRF2 activation in the heart induces glucose metabolic reprogramming and reduces cardiac dysfunction via upregulation of the pentose phosphate pathway. Cardiovasc Res 121, 339–352. 10.1093/cvr/cvae250.

58. Waypa, G.B., Smith, K.A., Mungai, P.T., Dudley, V.J., Helmin, K.A., Singer, B.D., Peek, C.B., Bass, J., Nelson, L., Shah, S.J., et al. (2024). Mitochondria regulate proliferation in adult cardiac myocytes. J Clin Invest 134. 10.1172/JCI165482.

59. Bae, J., Salamon, R.J., Brandt, E.B., Paltzer, W.G., Zhang, Z., Britt, E.C., Hacker, T.A., Fan, J., and Mahmoud, A.I. (2021). Malonate Promotes Adult Cardiomyocyte Proliferation and Heart Regeneration. Circulation 143, 1973–1986. 10.1161/CIRCULATIONAHA.120.049952.

60. Chen, Y., Wu, G., Li, M., Hesse, M., Ma, Y., Chen, W., Huang, H., Liu, Y., Xu, W., Tang, Y., et al. (2022). LDHA-mediated metabolic reprogramming promoted cardiomyocyte proliferation by alleviating ROS and inducing M2 macrophage polarization. Redox Biol 56, 102446. 10.1016/j.redox.2022.102446.

61. Vockley, J. (2020). Long-chain fatty acid oxidation disorders and current management strategies. Am J Manag Care 26, S147–S154. 10.37765/ajmc.2020.88480.

62. Wang, Y.P., Li, J.T., Qu, J., Yin, M., and Lei, Q.Y. (2020). Metabolite sensing and signaling in cancer. J Biol Chem 295, 11938–11946. 10.1074/jbc.REV119.007624.

63. Tu, C.E., Liu, Y.F., Liu, H.W., Jiao, C.M., Liu, Q., Hung, M.C., Li, P., Wan, X.B., Fan, X.J., and Wang, Y.L. (2025). D-ribose-5-phosphate inactivates YAP and functions as a metabolic checkpoint. J Hematol Oncol 18, 2. 10.1186/s13045-024-01655-1.

64. Huang, W., Lv, X., Liu, C., Zha, Z., Zhang, H., Jiang, Y., Xiong, Y., Lei, Q.Y., and Guan, K.L. (2012). The N-terminal phosphodegron targets TAZ/WWTR1 protein for SCFbeta-TrCP-dependent degradation in response to phosphatidylinositol 3-kinase inhibition. J Biol Chem 287, 26245–26253. 10.1074/jbc.M112.382036.

65. Flinn, M.A., Link, B.A., and O’Meara, C.C. (2020). Upstream regulation of the Hippo-Yap pathway in cardiomyocyte regeneration. Semin Cell Dev Biol 100, 11–19. 10.1016/j.semcdb.2019.09.004.

66. Sohal, D.S., Nghiem, M., Crackower, M.A., Witt, S.A., Kimball, T.R., Tymitz, K.M., Penninger, J.M., and Molkentin, J.D. (2001). Temporally regulated and tissue-specific gene manipulations in the adult and embryonic heart using a tamoxifen-inducible Cre protein. Circ Res 89, 20–25. 10.1161/hh1301.092687.

67. Patro, R., Duggal, G., Love, M.I., Irizarry, R.A., and Kingsford, C. (2017). Salmon provides fast and bias-aware quantification of transcript expression. Nat Methods 14, 417–419. 10.1038/nmeth.4197.

68. Love, M.I., Huber, W., and Anders, S. (2014). Moderated estimation of fold change and dispersion for RNA-seq data with DESeq2. Genome Biol 15, 550. 10.1186/s13059-014-0550-8.

69. Kolberg, L., Raudvere, U., Kuzmin, I., Adler, P., Vilo, J., and Peterson, H. (2023). g:Profiler-interoperable web service for functional enrichment analysis and gene identifier mapping (2023 update). Nucleic Acids Res 51, W207–w212. 10.1093/nar/gkad347.

70. Ackers-Johnson, M., Li, P.Y., Holmes, A.P., O’Brien, S.M., Pavlovic, D., and Foo, R.S. (2016). A Simplified, Langendorff-Free Method for Concomitant Isolation of Viable Cardiac Myocytes and Nonmyocytes From the Adult Mouse Heart. Circ Res 119, 909–920. 10.1161/CIRCRESAHA.116.309202.

71. Frezza, C., Cipolat, S., and Scorrano, L. (2007). Organelle isolation: functional mitochondria from mouse liver, muscle and cultured fibroblasts. Nat Protoc 2, 287– 295. 10.1038/nprot.2006.478.

72. Glancy, B., Willis, W.T., Chess, D.J., and Balaban, R.S. (2013). Effect of calcium on the oxidative phosphorylation cascade in skeletal muscle mitochondria. Biochemistry 52, 2793–2809. 10.1021/bi3015983.

73. Messer, J.I., Jackman, M.R., and Willis, W.T. (2004). Pyruvate and citric acid cycle carbon requirements in isolated skeletal muscle mitochondria. Am J Physiol Cell Physiol 286, C565–572. 10.1152/ajpcell.00146.2003.

74. Fisher-Wellman, K.H., Davidson, M.T., Narowski, T.M., Lin, C.T., Koves, T.R., and Muoio, D.M. (2018). Mitochondrial Diagnostics: A Multiplexed Assay Platform for Comprehensive Assessment of Mitochondrial Energy Fluxes. Cell Rep 24, 3593– 3606.e3510. 10.1016/j.celrep.2018.08.091.

75. Krumschnabel, G., Eigentler, A., Fasching, M., and Gnaiger, E. (2014). Use of safranin for the assessment of mitochondrial membrane potential by high-resolution respirometry and fluorometry. Methods Enzymol 542, 163–181. 10.1016/b978-0-12-416618-9.00009-1.

76. Lavine, K.J., Kovacs, A., Weinheimer, C., and Mann, D.L. (2013). Repetitive myocardial ischemia promotes coronary growth in the adult mammalian heart. J Am Heart Assoc 2, e000343. 10.1161/JAHA.113.000343.

77. Hui, S., Cowan, A.J., Zeng, X., Yang, L., TeSlaa, T., Li, X., Bartman, C., Zhang, Z., Jang, C., Wang, L., et al. (2020). Quantitative Fluxomics of Circulating Metabolites. Cell Metab 32, 676–688.e674. 10.1016/j.cmet.2020.07.013.

78. Hahn, V.S., Petucci, C., Kim, M.S., Bedi, K.C., Jr., Wang, H., Mishra, S., Koleini, N., Yoo, E.J., Margulies, K.B., Arany, Z., et al. (2023). Myocardial Metabolomics of Human Heart Failure With Preserved Ejection Fraction. Circulation 147, 1147– 1161. 10.1161/circulationaha.122.061846.

79. Bankhead, P., Loughrey, M.B., Fernández, J.A., Dombrowski, Y., McArt, D.G., Dunne, P.D., McQuaid, S., Gray, R.T., Murray, L.J., Coleman, H.G., et al. (2017). QuPath: Open source software for digital pathology image analysis. Sci Rep 7, 16878. 10.1038/s41598-017-17204-5.

80. Schindelin, J., Arganda-Carreras, I., Frise, E., Kaynig, V., Longair, M., Pietzsch, T., Preibisch, S., Rueden, C., Saalfeld, S., Schmid, B., et al. (2012). Fiji: an open-source platform for biological-image analysis. Nat Methods 9, 676–682. 10.1038/nmeth.2019.

