## Supplemental Figures for "Suppression of Fatty Acid Oxidation Rewires Pentose Phosphate Pathway Flux to Enable Cardiomyocyte Cell Cycle Reentry"

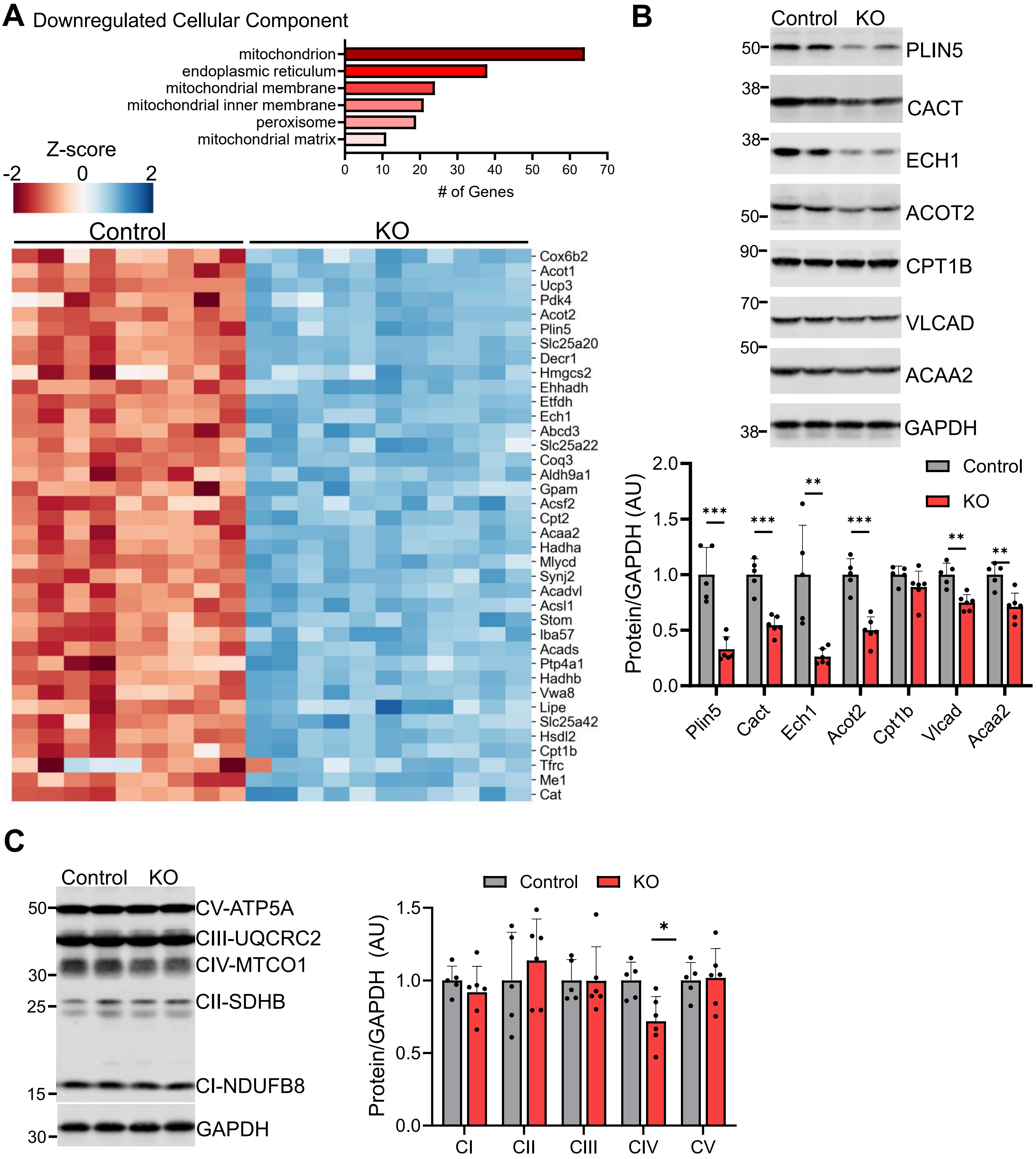


**Figure S1: Mitochondrial remodeling in postnatal PPARαKO hearts.** (A) GO enrichment analysis of downregulated genes and heat map of mitochondrion gene set. (B) Representative immunoblot and quantification, normalized to GAPDH, of mitochondrial protein changes in control (n=5) and icsPPARαKO (n=6) hearts 8 weeks post TAM. (C) Representative immunoblot and quantification of mitochondrial electron transport chain proteins in control (n=5) and icsPPARαKO (n=6) hearts. * $p<0.05$, ** $p<0.01$, *** $p<0.001$, and *** $P<0.0001$ by two tailed t-test.

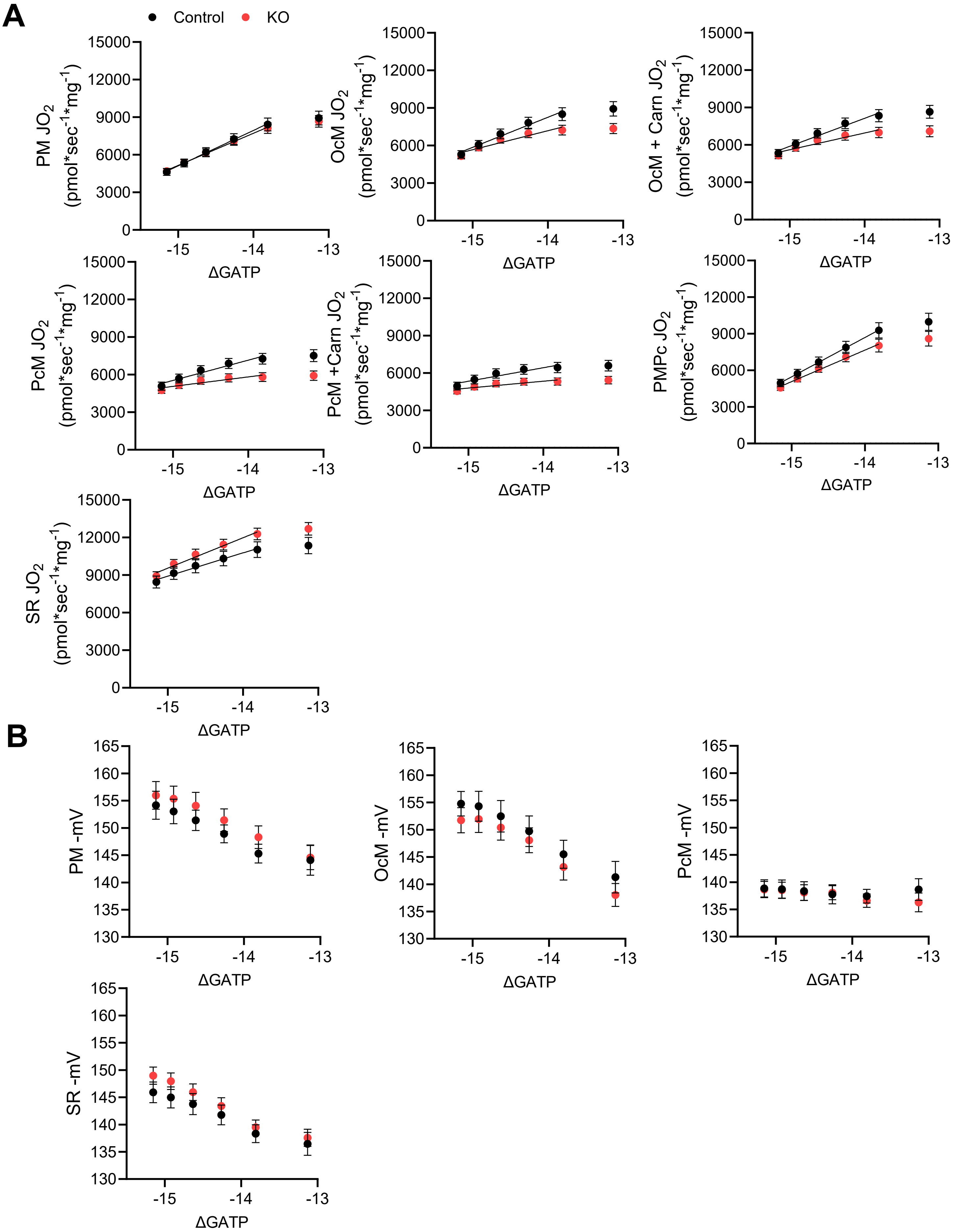


**Figure S2: Mitochondria from icsPPARαKO hearts have a reduced capacity for fatty acid fuels.** (A) Respiration as a function of energetic demand by creatine kinase clamp and (B) membrane potential from control (n=8) and icsPPARαKO (n=10) hearts supplied with the denoted substrates. PM: pyruvate/malate, OcM: octanoyl-L-carnitine/malate, PcM: palmitoyl-L-carnitine/malate, SR: succinate/rotenone, Carn: carnitine.

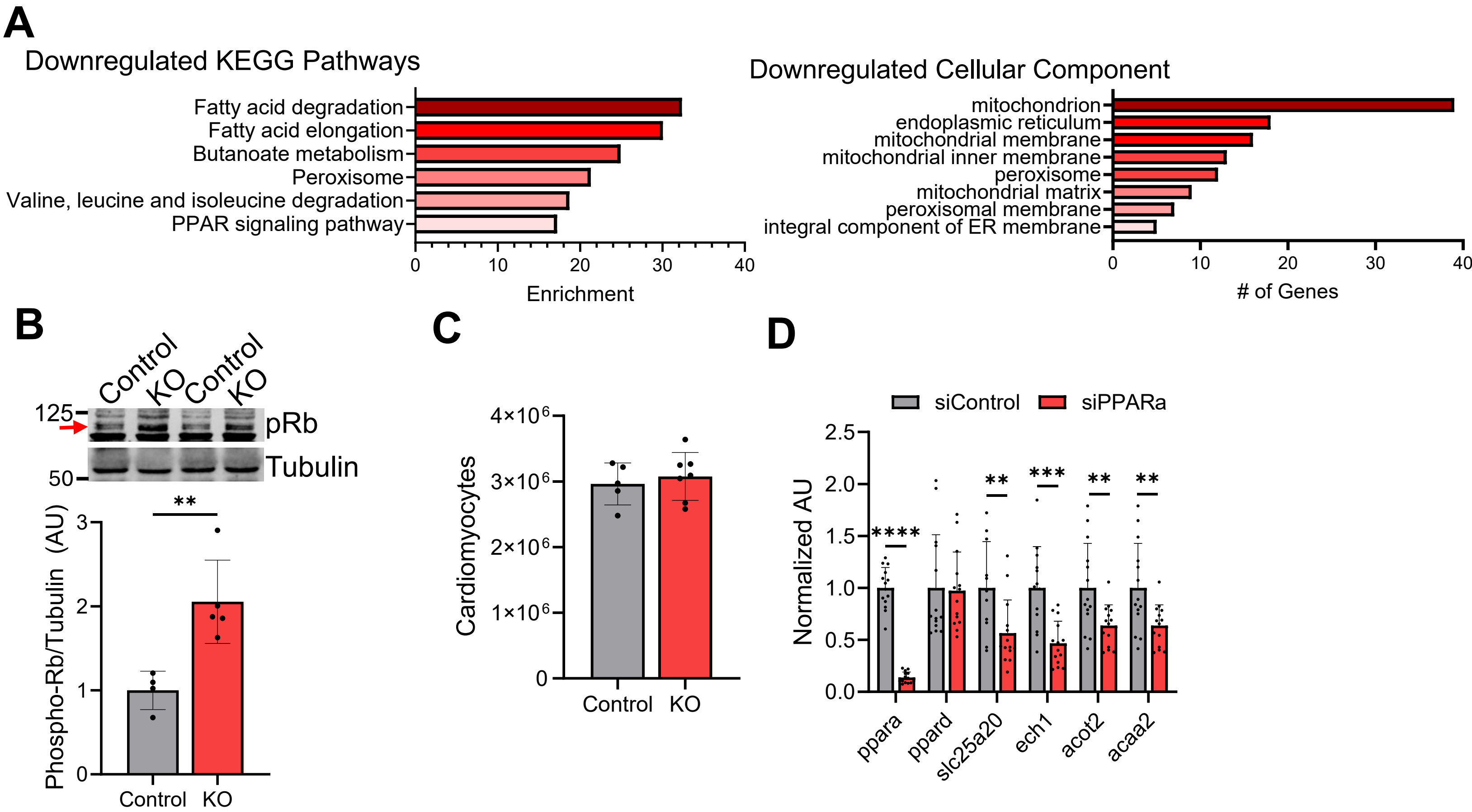


**Figure S3: Additional cell cycle analysis of postnatal PPARαKO cardiomyocytes.** (A) KEGG pathway GO enrichment analysis of downregulated genes in control and icsPPARαKO isolated cardiomyocyte RNA-seq 7 days post TAM (n=4 hearts). (B) Rb phosphorylation and quantification (below) normalized to tubulin, in control (n=4) and icsPPARαKO (n=5) isolated cardiomyocytes. (C) Total cardiomyocyte number in control (n=5) and icsPPARαKO (n=7) hearts. (D) Relative PPARα and target gene expression levels in control and PPARα siRNA treated NRVMs (n=6-7 independent experiments, 1-2 technical replicates per experiment). * $p<0.05$, ** $p<0.01$, *** $p<0.001$, and *** $P<0.0001$ by two tailed t-test.

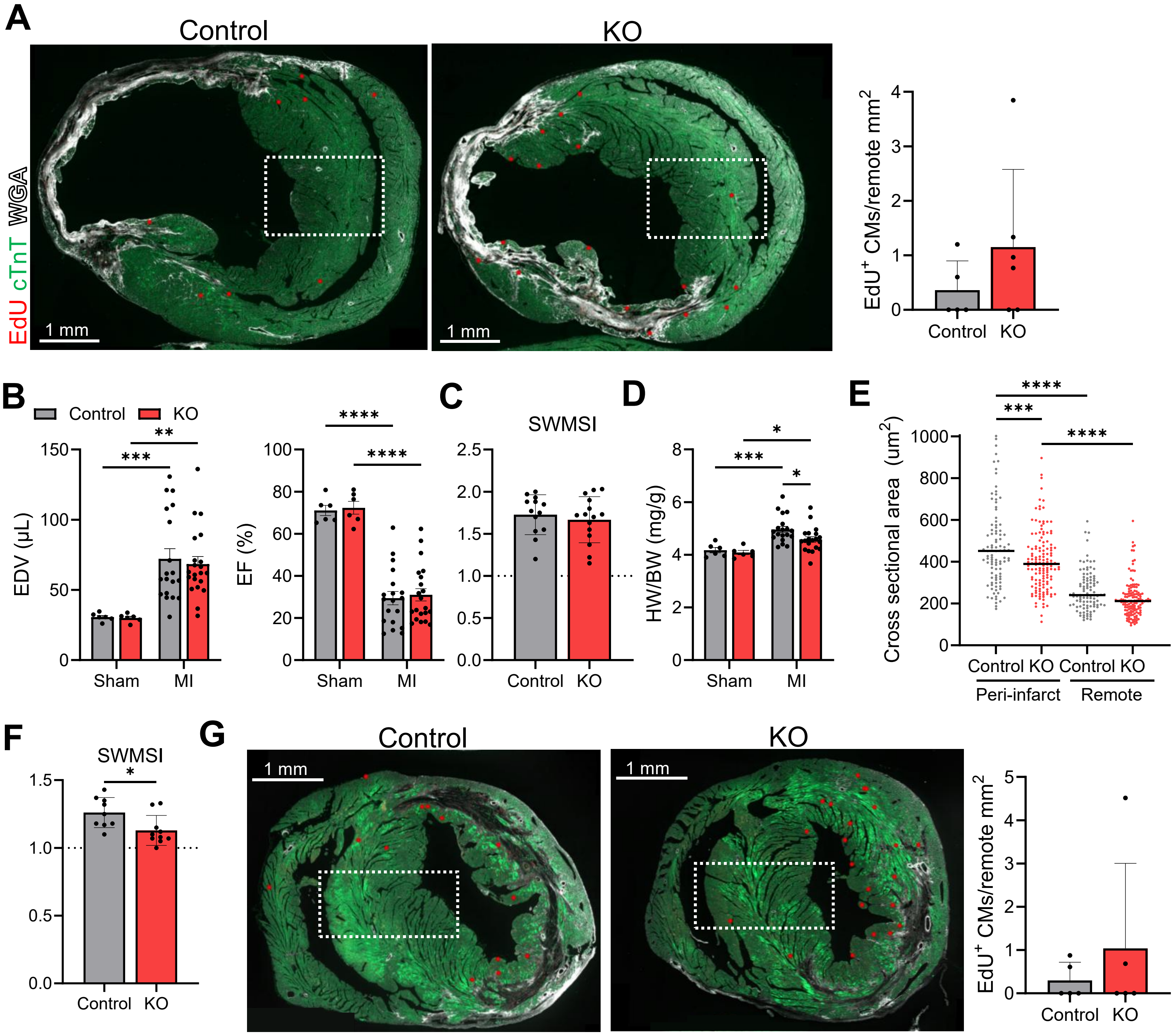


**Figure S4: icsPPARαKO cardiac function and remodeling following models of ischemic injury.** (A) Representative fluorescent microscopy and quantification of cardiac remote zone cardiomyocyte EdU incorporation post-MI in control (n=5) and icsPPARαKO (n=5) hearts. (B) Echocardiographic measurements of end-diastolic volume (EDV) and ejection fraction (EF) of control and icsPPARαKO hearts 4 weeks following Sham or MI surgery. (C) Segmental Wall motion score index (SWMSI) of control icsPPARαKO 4 weeks following MI surgery. Dotted line represents normal (sham) SWMSI. (D) Heart weight normalized to body weight of control and icsPPARαKO hearts 4 weeks following Sham or MI surgery (n=6 control sham, n=6 icsPPARαKO sham, n=19 control MI, n=21 icsPPARαKO MI). (E) Cardiomyocyte cross-sectional area within peri-infarct and remote cardiac histology zones in control (n=5) and icsPPARαKO (n=7) hearts 4 weeks post MI (20 cells per heart). (F) SWMSI of control (n=9) icsPPARαKO (n=10) 4 weeks following closed-chest ischemia/reperfusion (CCIR) surgery. Dotted line represents normal (sham) SWMSI. (G) Representative fluorescent microscopy and quantification of cardiac remote zone (area defined by dotted rectangle) cardiomyocyte EdU incorporation post-CCIR in control (n=5) and icsPPARαKO (n=6) hearts. * $p<0.05$, ** $p<0.01$, *** $p<0.001$, and *** $P<0.0001$ by two-tailed t-test (A, C, F, G) or two-way ANOVA (B, D, E).

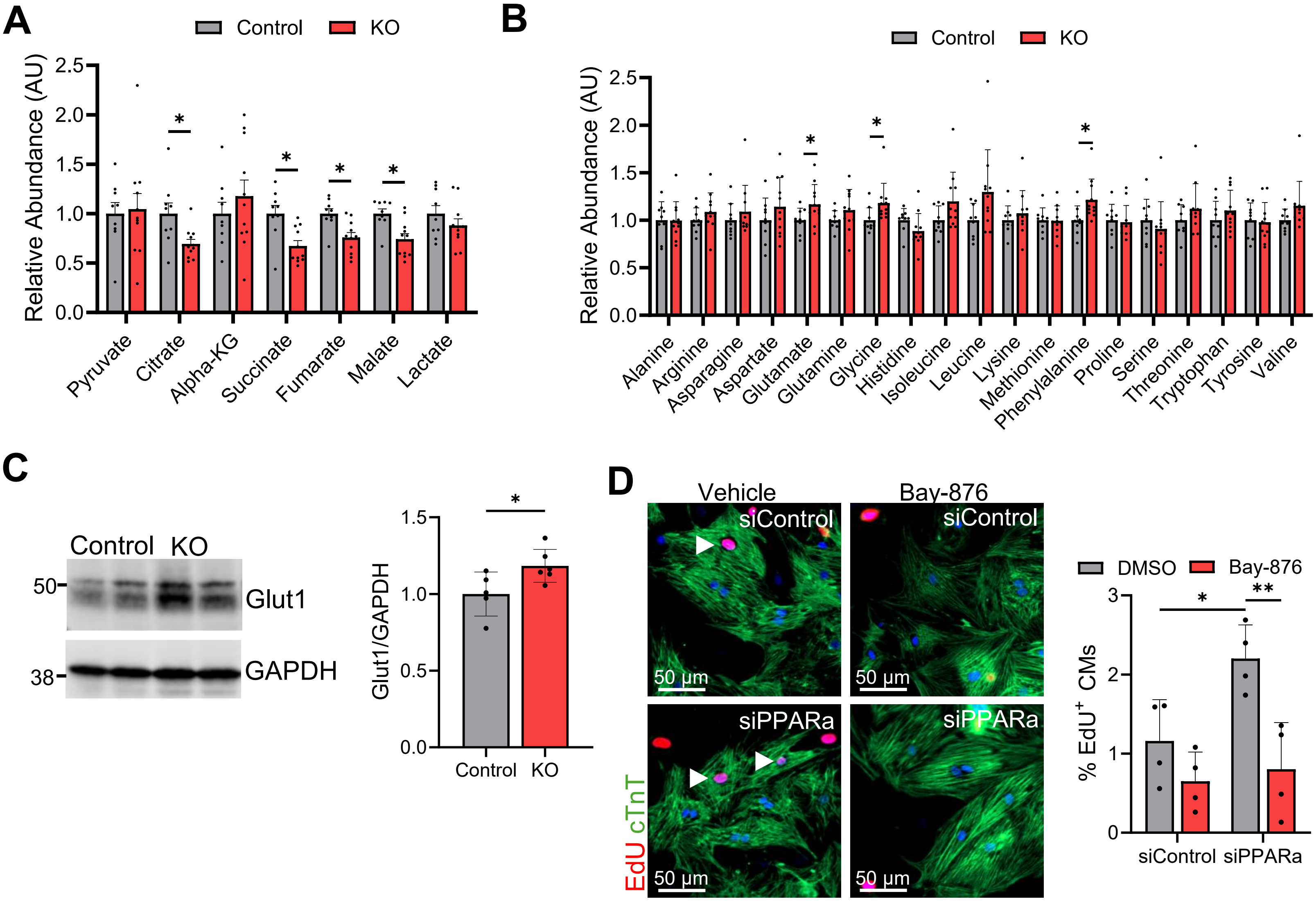



**Figure S5: Cardiac metabolite changes and glucose transport with PPARα loss of function.** Relative abundance shown in arbitrary units (AU) of (A) organic acids and (B) amino acids in control (n=9) and icsPPARαKO (n=11) hearts. (C) Representative immunoblot and quantification of Glut1 protein in control (n=5) and icsPPARαKO (n=6) hearts. (D) Representative fluorescent microscopy and quantification of $EdU^+$ cardiomyocytes in control and PPARα siRNA knockdown NRVMs treated with vehicle or Bay 876 (20 µM). (n=4 independent experiments, >1,000 CMs per replicate). * p<0.05, ** p<0.01, *** p<0.001, and *** P<0.0001 by two-tailed t-test (A-C) or two-way ANOVA (D).

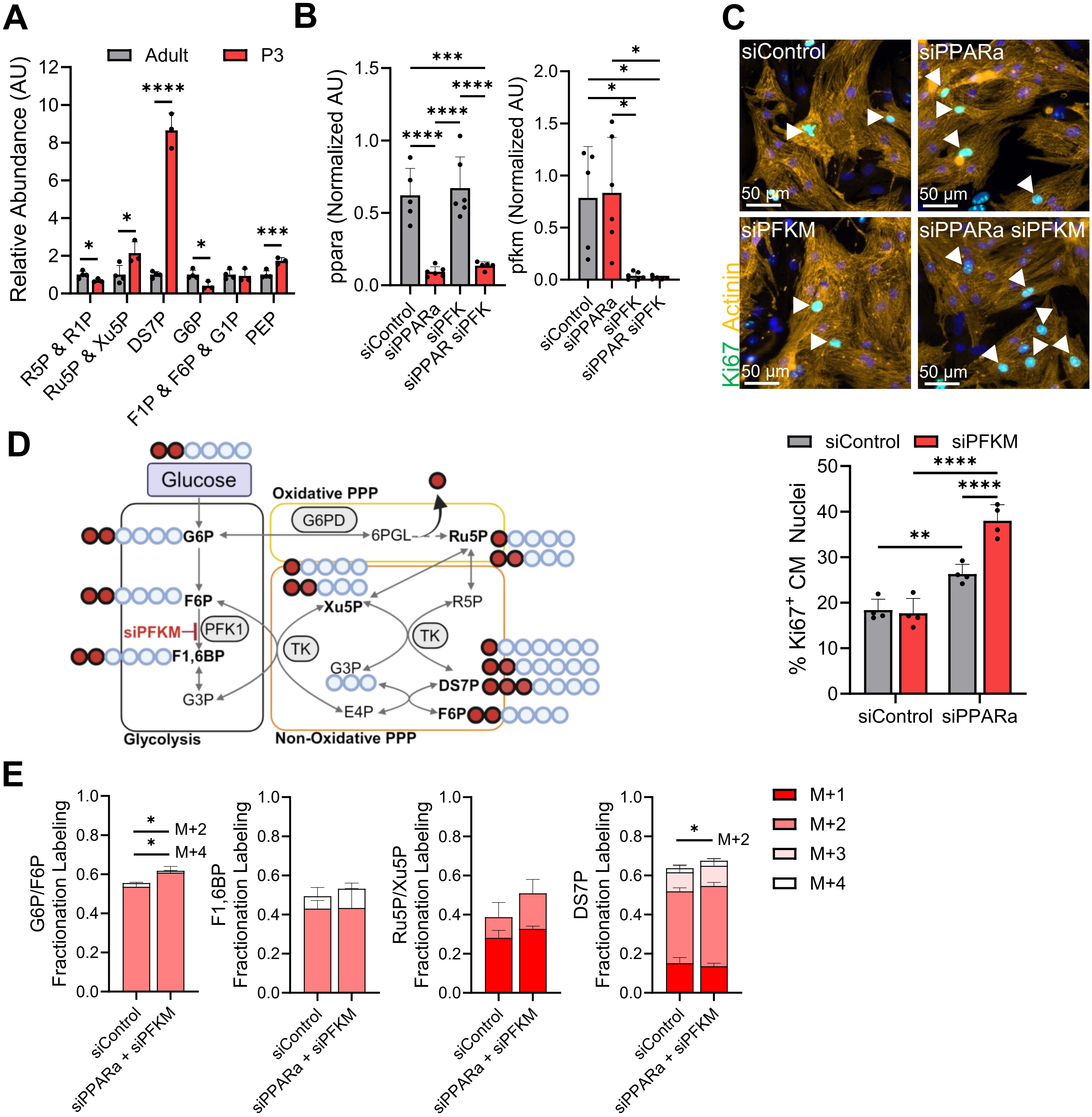


**Figure S6: Enhanced pentose phosphate pathway flux regulates cardiomyocyte cell cycle activity with PPARα loss of function.** (A) Relative abundance of glycolytic and PPP intermediates in adult (n=4) and postnatal day 3 (P3: n=3, 3 combined hearts per n) hearts. (B) PPARα and PFKM gene levels in control, PPARα, PFK, and PPARα plus PFKM siRNA treated NRVMs. (n=3 independent experiments, 1-2 technical replicates per experiment). (C) Representative fluorescent microscopy and quantification (below) of $Ki67^+$ cardiomyocytes in control, PPARα, PFKM, and PPARα + PFKM siRNA treated NRVM culture. (D) Schematic of $[1,2\text{-}^{13}C_2]$-glucose isotopologue labeling of glycolytic and PPP intermediates. (E) Stead-state isotopologue fractional labeling of glycolytic and PPP intermediates in control and PPARα + PFKM siRNA treated NRVMs (n=2 biological replicates, 2 technical replicates per experiment). * $p<0.05$, ** $p<0.01$, *** $p<0.001$, and *** $P<0.0001$ by two-tailed t-test (A, E) or two-way ANOVA (B, C).

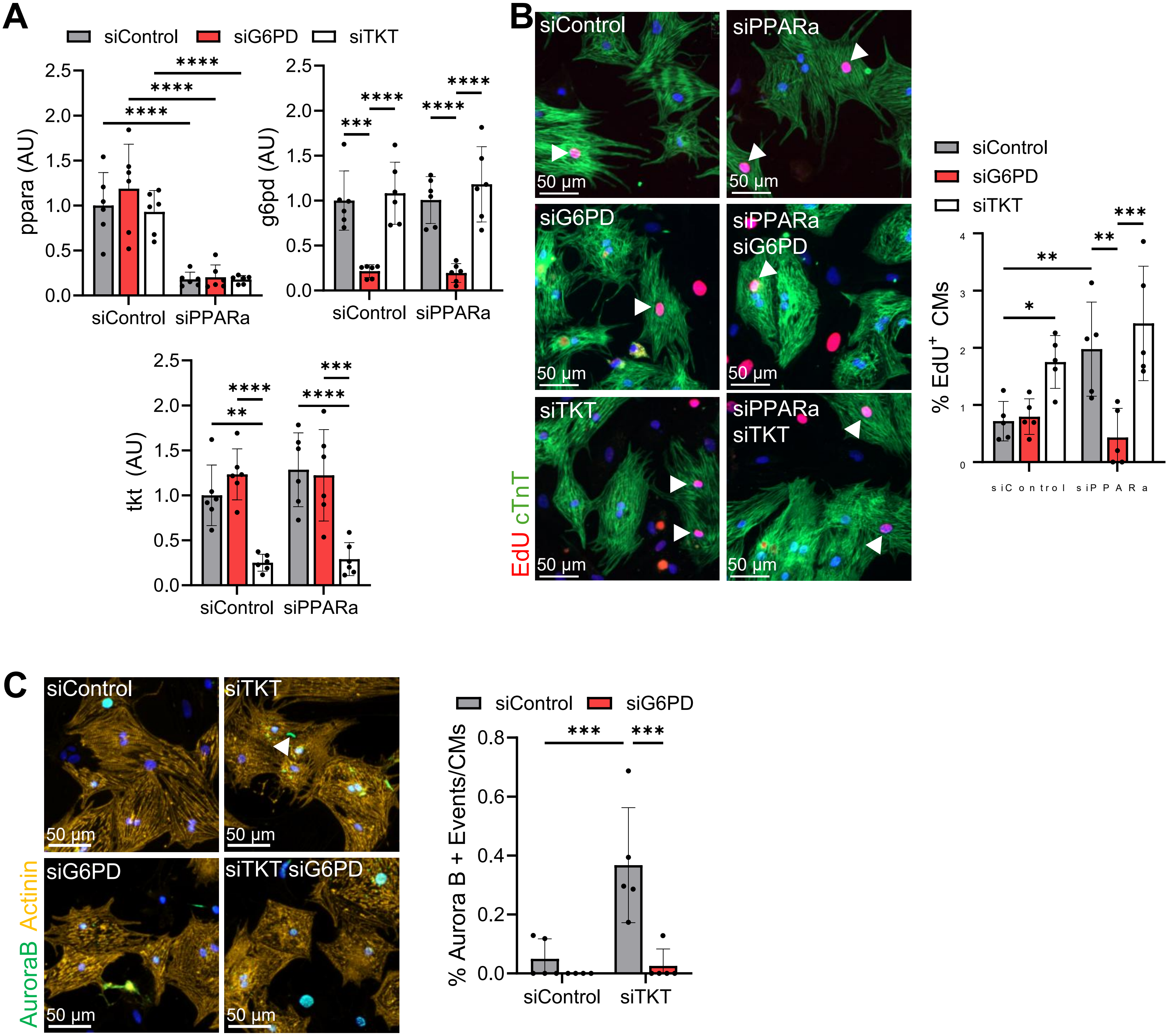



**Figure S7: Pentose phosphate pathway activity is necessary and sufficient to drive cardiomyocyte cell cycle activity with PPARα KD.** (A) PPARα, TKT and G6PD gene levels in NRVMs following siRNA treatment conditions as described. (n=3 independent experiments, 2 technical replicates per experiment). (B) Representative fluorescent microscopy and quantification of $EdU^+$ cardiomyocytes in control and PPARα siRNA knockdown NRVMs treated with G6PD and TKT siRNA. (n=5 independent experiments, >300 CMs per replicate). (C) Representative fluorescent microscopy and quantification of cardiomyocytes undergoing $AuroraB^+$ cytokinetic events in control, TKT, G6PD or TKT + G6PD siRNA-treated NRVM cell culture. (n=4 independent experiments, >300 CMs per replicate). * $p<0.05$, ** $p<0.01$, *** $p<0.001$, and *** $P<0.0001$ by two-way ANOVA.

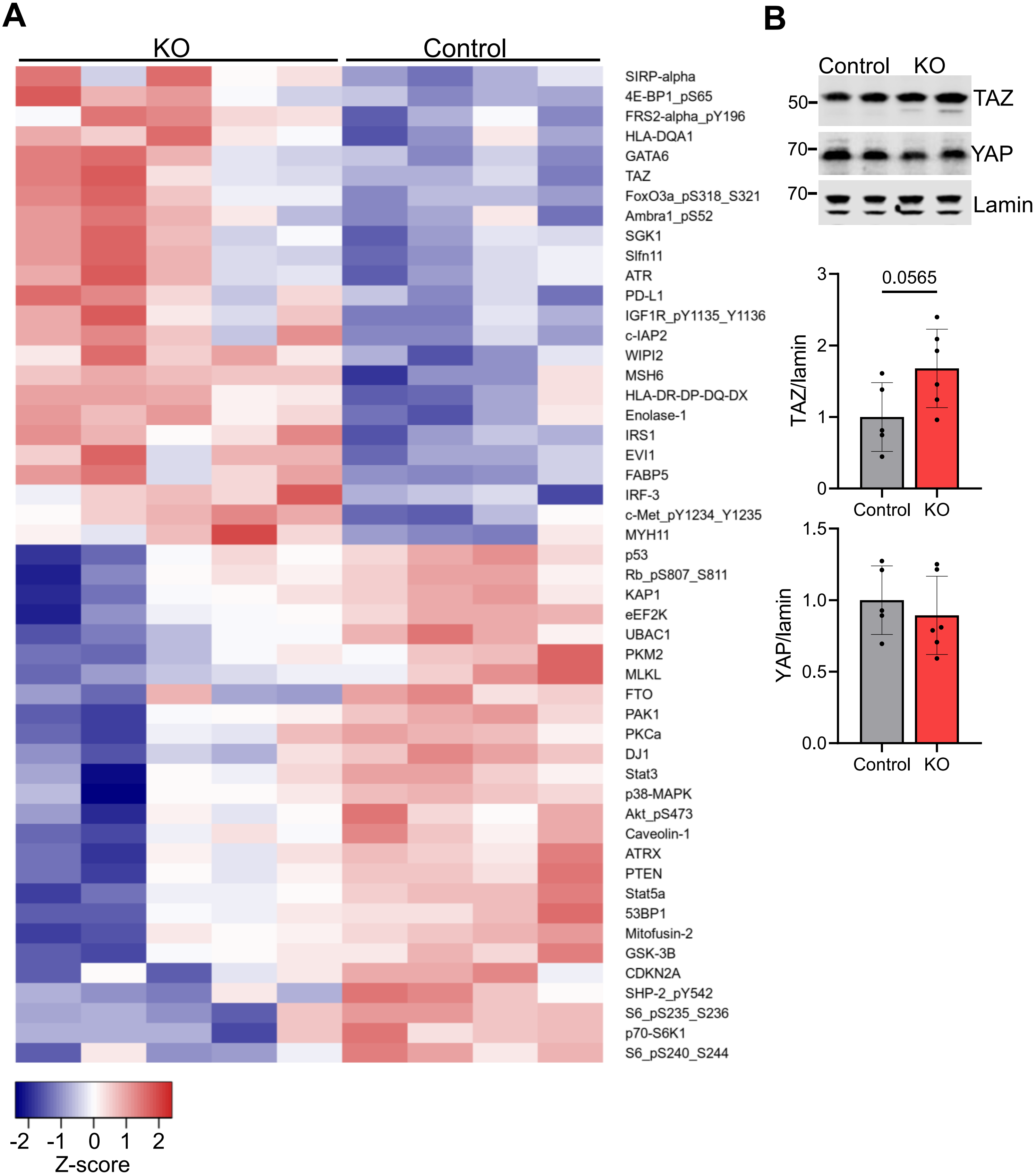


**Figure S8: Nuclear TAZ, but not YAP, is increased in icsPPARαKO hearts.** (A) Heatmap of significant protein and phosphoprotein changes in icsPPARαKO isolated cardiomyocytes (FC>1.1) by reverse phase protein array (RPPA) (n=5 KO and n=4 control hearts). (B) Representative immunoblot and quantification of nuclear TAZ and YAP from control and icsPPARαKO hearts (n=5 control, n=6 KO hearts). * $p<0.05$, ** $p<0.01$, *** $p<0.001$, and *** $P<0.0001$ by two-tailed t-test.
